# Endothelial protein C receptor (EPCR/CD201) is a host receptor for Langya, Mojiang, and other parahenipaviruses

**DOI:** 10.64898/2026.12.23.776365

**Authors:** Elena Blanco-Romero, Phillip Pymm, Ariel Isaacs, Wee Chee Yap, Xiao-Ai Zhang, Adam J. Roberts, James Jung, Noah Hayes, Li-Jin Chan, Jerry Jiaheng Chen, Giulia Gallo, Nazia Thakur, Yu Shang Low, Li Lynn Tan, Bronte A. Johnstone, Amy Adair, Ruklanthi de Alwis, Zhiheng Yu, Debnath Ghosal, Wei Liu, Dalan Bailey, Daniel Watterson, Lin-Fa Wang, Wai-Hong Tham, Gavin J. Wright

## Abstract

Henipaviruses such as Nipah and Hendra are a major public health concern across Southeast Asia due to the distribution of fruit bats which carry these viruses. A closely-related family, the parahenipaviruses are shrew-borne and include Langya virus which causes respiratory disease in humans. Henipaviruses use EphrinB family members as host entry receptors but no equivalent protein has been identified for the parahenipaviruses preventing the testing of therapeutics and vaccines. Here we show that Endothelial protein C receptor (EPCR) is an entry receptor for Langya and other related parahenipaviruses. Host cells could be rendered permissible or refractory to infection by either over-expression or loss of EPCR by pseudotyped viruses and the authentic Langya virus. We confirm EPCR is the likely receptor used in natural hosts by demonstrating parahenipavirus glycoprotein binding to EPCR from three shrew genera (*Crocidura*, *Sorex*, *Suncus*) as well as cats, providing a zoonotic transmission route to humans. We solved cryo-EM co-complex structures of Langya, Mojiang, and Wenzhou G proteins bound to human and shrew EPCRs identifying an interface that can be targeted with *de novo* designed blocking nanobodies and a humanised antibody that had neutralising activity. A globally-distributed subclade of parahenipaviruses including Melian (West Africa), Denwin (Europe), and Daeryong (Korea) did not bind EPCR, but human EPCR binding was conferred by as few as five mutations. Our results establish EPCR as the entry receptor for parahenipaviruses, reveal host binding tropisms to inform surveillance, and develop therapeutics to combat future parahenipavirus outbreaks.

## Introduction

Hendra virus (HeV) and Nipah virus (NiV) are zoonotic paramyxoviruses that are known to cause severe haemorrhagic diseases with high fatality frequencies in humans^1^. Fruit bats (*Pteropodidae*) are a known reservoir species and sequencing-based surveillance studies from bat excreta have identified related viruses including Cedar (CedV)^2^, Ghanaian bat henipavirus (GhV)^3^ and Angavokely (AngV) viruses^4^ that taxonomically group into the eponymous *Henipavirus* genus. Related but distinct viruses have also been identified from sequencing surveys that infect small mammals, particularly shrews, that include Gamak (GAKV)^5^, Denwin (DewV), and Melian (MeliV)^6^ viruses which are now recognised as a separate genus: *Parahenipavirus*. Within this group is also Langya virus (LayV), an emerging zoonotic pathogen that is responsible for occasional human infections in China with symptoms that include fever, respiratory distress, and severe pneumonia^7^. In addition, Mojiang virus (MojV), the first parahenipavirus to be identified in 2014, was identified from rats (*Rattus tanezumi*) in an abandoned mine, where previously three individuals contracted fatal pneumonia^8^ (Fig. 1a).

**Figure 1:**
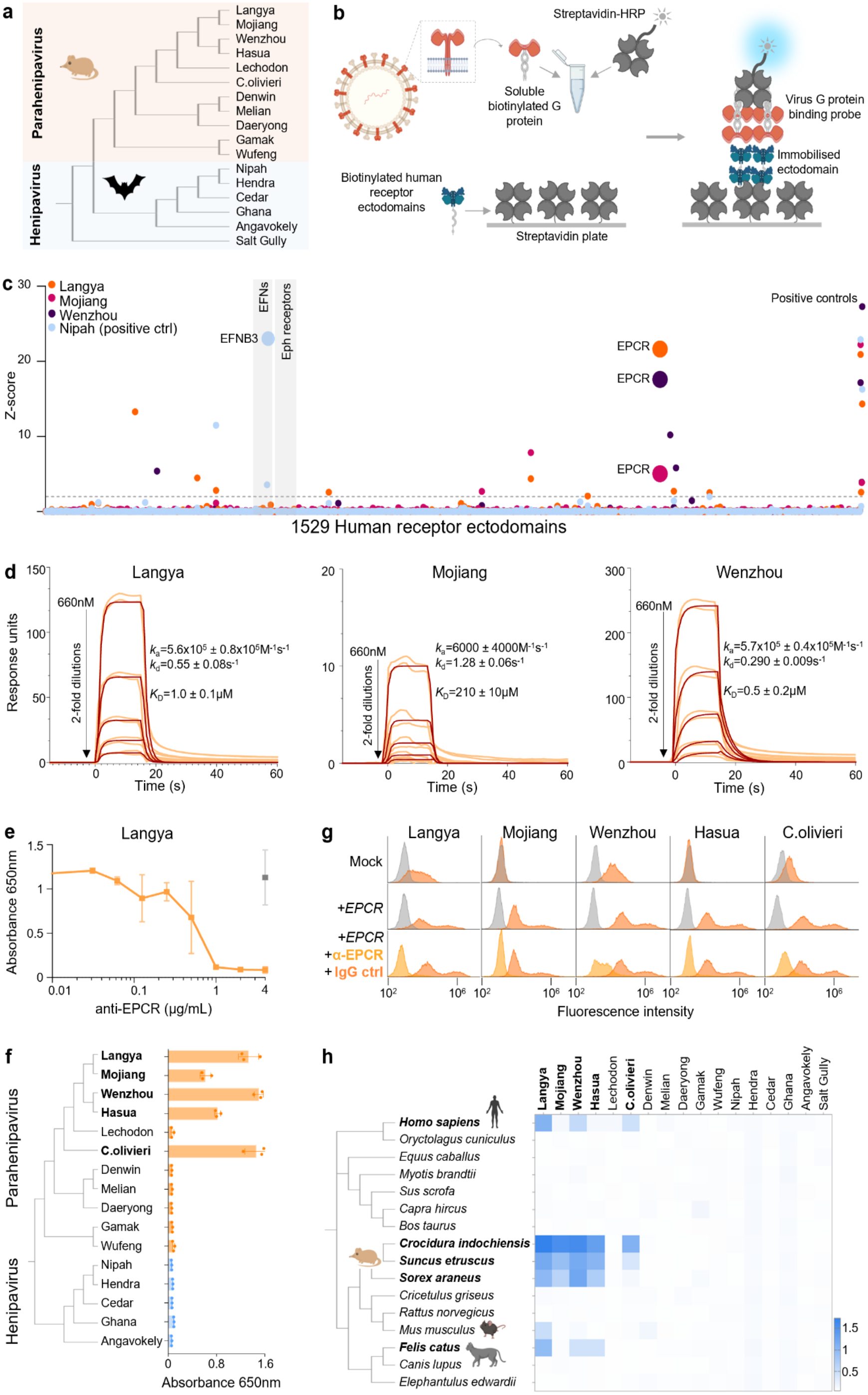
A human receptor discovery platform identifies EPCR as a candidate receptor for LayV and other parahenipavirus G proteins. **(a)** Phylogenetic tree showing virus relationships and primary natural reservoir host species within the *Henipavirus* and *Parahenipavirus* genera. **(b)** Schematic of the SAVEXIS technique used to identify direct extracellular protein interactions within a library of human receptor ectodomains. **(c)** SAVEXIS identified EPCR as a common interactor of LayV, MojV and WzAaHV1 G proteins, NiV G protein was used as a positive control. Dotted line = Z-score of two. (**d**) Biophysical analysis of LayV, MojV and WzAaHV1 G protein-EPCR interaction using SPR. The purified soluble EPCR ectodomain was injected at the indicated concentrations over immobilised G proteins; data from a representative experiment (two biological replicates) are shown. Binding data (orange lines; two technical replicates) were fitted to a 1:1 binding model (red lines). **(e)** Biotinylated EPCR soluble ectodomain was immobilised on a streptavidin-coated plate and binding quantified with a LayV G protein clustered around HRP-conjugated streptavidin. Binding was prevented by preincubation with a mouse anti-EPCR monoclonal antibody (orange line) but not with isotype control (grey). Data points represent means ± s.d.; *n* = 3. **(f)** Human EPCR directly bound G proteins from a subclade of parahenipaviruses. SAVEXIS binding assay using human EPCR as an immobilised bait. Parahenipavirus are shown in orange and henipaviruses in blue. Bars represent means ± s.d.; *n* = 3. **(g)** Biotinylated parahenipavirus G proteins were clustered using a streptavidin-phycoerythrin conjugate and used to stain HEK293 cells transfected with a plasmid encoding human EPCR relative to mock-transfected controls. Staining could be blocked back to a negative control by preincubating transfected cells with a rabbit monoclonal anti-EPCR antibody. **(h)** Summary of SAVEXIS binding activity of henipavirus G proteins and EPCR orthologues from different mammalian hosts confirming shrews as natural hosts and cats as a possible transmission route to humans. Colour scale represents the absorbance median from three independent experiments.

Identifying the host entry receptor for viruses is crucial to understand virus host and tissue tropism. In addition, it is often a prerequisite for the development and testing of vaccines and antiviral therapeutics including blocking affinity reagents and soluble decoy receptors. All paramyxoviruses encode two membrane-anchored envelope proteins: the attachment glycoprotein (variably known as the “G”, H or HN protein) that binds to host cell surface receptors, and a fusogenic “F” protein which drives the fusion of virus and cellular membranes^9^. The G proteins of NiV and HeV can directly interact with either Ephrin-B2^10,11^ or Ephrin-B3^11,12^ to enter cells; however, the host entry receptors for LayV, MojV, or any other parahenipavirus, are not known^13,14^. Here, we use a systematic human receptor discovery platform to identify EPCR as a functional receptor for LayV and other related viruses within a subclade of parahenipaviruses. We use receptor binding assays to confirm shrews as natural hosts and use a family of receptor co-complex structures to design and select antibodies with therapeutic potential.

## Results

### EPCR directly interacts with Langya and Mojiang and Wenzhou G protein

To identify host receptors for LayV, MojV and Wenzhou (WzAaHV1) viruses, we first expressed the globular membrane-distal head region of the viral G protein^14^ as a soluble recombinant enzymatically monobiotinylated ectodomain in mammalian cells (Supplementary Fig. 1a,b). The biotinylated monomeric G proteins were then clustered around a streptavidin-HRP conjugate to create a highly avid binding reagent for use in a scalable arrayed multi-valent extracellular interaction screen (SAVEXIS) assay^15^. This was used to systematically probe a genome-scale library of 1529 human cell surface receptor ectodomains arrayed in microtitre plates (Fig. 1b). A single human receptor ectodomain corresponding to the Endothelial protein C Receptor (EPCR / CD201) was a shared interaction between all three parahenipaviruses (Fig. 1c). Beyond the positive control (NiV) we did not observe any interactions with the eight ephrin or fourteen ephrin receptors (Fig. 1c). To confirm the specificity of the interaction and calculate biophysical binding parameters, we used purified proteins and surface plasmon resonance (SPR) to show that the three parahenipaviruses G proteins directly interacted with human EPCR (Fig. 1d). Binding data using EPCR as the analyte fitted well to a 1:1 binding model and both LayV and WzAaHV1 G proteins interacted with a higher affinity (*K*_D_ = 0.5 to 1.0 μM) compared to MojV which was comparatively weak (*K*_D_ > 200 μM). The EPCR interaction with LayV G protein could be blocked in a dose-dependent manner with an anti-EPCR monoclonal antibody (Fig. 1e). LayV is the only parahenipavirus that has been shown to definitively infect humans^7^. To determine EPCR usage across the wider henipavirus family, we expressed soluble recombinant forms of their G proteins (Supplementary Fig. 1b) and systematically tested them for binding to human EPCR using the SAVEXIS assay (Fig. 1f). We observed that related parahenipaviruses first identified in Germany (Hasua, HasV)^16^, and West Africa (C. olivieri virus, COHV-1)^17^ exhibited detectable binding to human EPCR whereas viruses of the neighbouring clades including DenV, MeliV and GAKV parahenipaviruses did not (Fig. 1f). One outlier was Lechodon (LechV) virus which, although phylogenetically closer to LayV than COHV-1 virus, did not bind (Fig. 1f). We again used SPR to show that the COHV-1 G protein bound human EPCR with a higher affinity that was comparable to LayV and WzAaHV1 whilst the affinity with HasV was weaker (Supplementary Fig. 1c). Separately, we showed that bright staining of HEK293 cells with LayV, MojV, WzAaHV1, HasV and COHV-1 G proteins clustered around fluorescent streptavidin was increased upon transfection with a plasmid encoding the full length *EPCR* gene, and could be prevented by pre-incubating the cells with an anti-EPCR antibody (Fig. 1g). We noted that LayV, WzAaHV1 and COHV1-G proteins were able to stain untransfected control HEK293 cells suggesting a low level of endogenous EPCR expression on HEK293 cells (Fig. 1g).

Wildlife virus sampling surveys for LayV and other parahenipaviruses have repeatedly revealed shrews as the likely parahenipavirus reservoir^18^. Because shrews are small, elusive, and nocturnal, human-shrew interactions are not common, raising important questions about likely zoonotic transmission routes. To investigate this, we expressed EPCR orthologues from a range of livestock and companion animals, rodents, and three shrew genera including red-(*Sorex*) and white-toothed (*Crocidura*, *Suncus*) shrews (Supplementary Fig. 1d). Using our receptor binding assay, we showed that the LayV G protein interacted with EPCR orthologues from all shrews, mouse (*Mus*), and, surprisingly, cats: a predatory companion animal which may provide an intermediate reservoir due to close human contact (Fig. 1h). Similarly, MojV, WzAaHV1, HasV, and COHV-1 G proteins interacted with all three shrew and cat EPCR proteins (Fig. 1h). We did not detect any interactions between dog or goat EPCR orthologues and LayV G proteins: two domestic animals that were previously reported as potential reservoirs by serological survey^18^. Again, we observed no biochemical activity with the LechV sequence and so we cannot rule out the recombinant protein is not active. It is also noticeable that G proteins from the subclade of parahenipaviruses that included DenV, MeliV, and GAKV did not bind EPCR from any of the tested species suggesting these viruses use a different entry receptor (Fig. 1h). Taken together, these data identify EPCR as a parahenipavirus receptor and reveal likely virus animal reservoirs and transmission routes to human infection.

### EPCR is the functional entry receptor for Langya and other parahenipaviruses

EPCR is a type I membrane protein that is expressed on a wide range of cell types, including most leukocytes, epithelial cells, and the vascular endothelium of major blood vessels; however, it has not previously been reported as a receptor for viruses^19,20^. It is structurally related to the MHCI/CD1 family of proteins by forming a hydrophobic groove composed of two alpha helices bounded by a membrane-proximal beta-pleated sheet although lacks the Ig-like alpha3 domain and associated beta2-microglobulin^21^. Binding of the endogenous ligand - activated protein C - promotes internalisation of EPCR by endocytosis^22^. To demonstrate that EPCR could function as an entry receptor, we pseudotyped replication-defective lentiviruses with the G and F proteins from LayV, MojV, WzAaHV1 and HasV (Supplementary Fig. 2a). Using publicly accessible databases, we identified that *EPCR* was highly transcribed in the human A549 alveolar epithelial cell line (Supplementary Fig. 2b) and showed that this cell line was permissive to LayV pseudotyped virus infection (Fig. 2a). We used CRISPR-mediated targeting of *EPCR* to select two clonal lines lacking EPCR which rendered them refractory to LayV pseudotyped virus infection demonstrating EPCR was essential for infection (Fig. 2a, Supplementary Fig. 2c). This effect could be rescued by transducing cells with lentiviruses encoding EPCR demonstrating that EPCR was essential and sufficient for infection (Fig. 2a). Consistent with our finding that HEK293 cells had endogenous levels of receptor, overexpression of EPCR only modestly increased pseudotyped LayV infection but could be inhibited by addition of a monoclonal antibody specific for EPCR (Fig. 2b). A more striking result was observed by using hamster BHK-21 cells, which were largely refractory to infection, but were rendered highly infectable to LayV by overexpressing EPCR (Fig. 2c). We further demonstrated that EPCR was a functional receptor for MojV, WzAaHV1, and HasV by showing increased infection of pseudotyped viruses in HEK293 cells transfected with plasmids encoding human EPCR (Fig. 2d).

**Figure 2:**
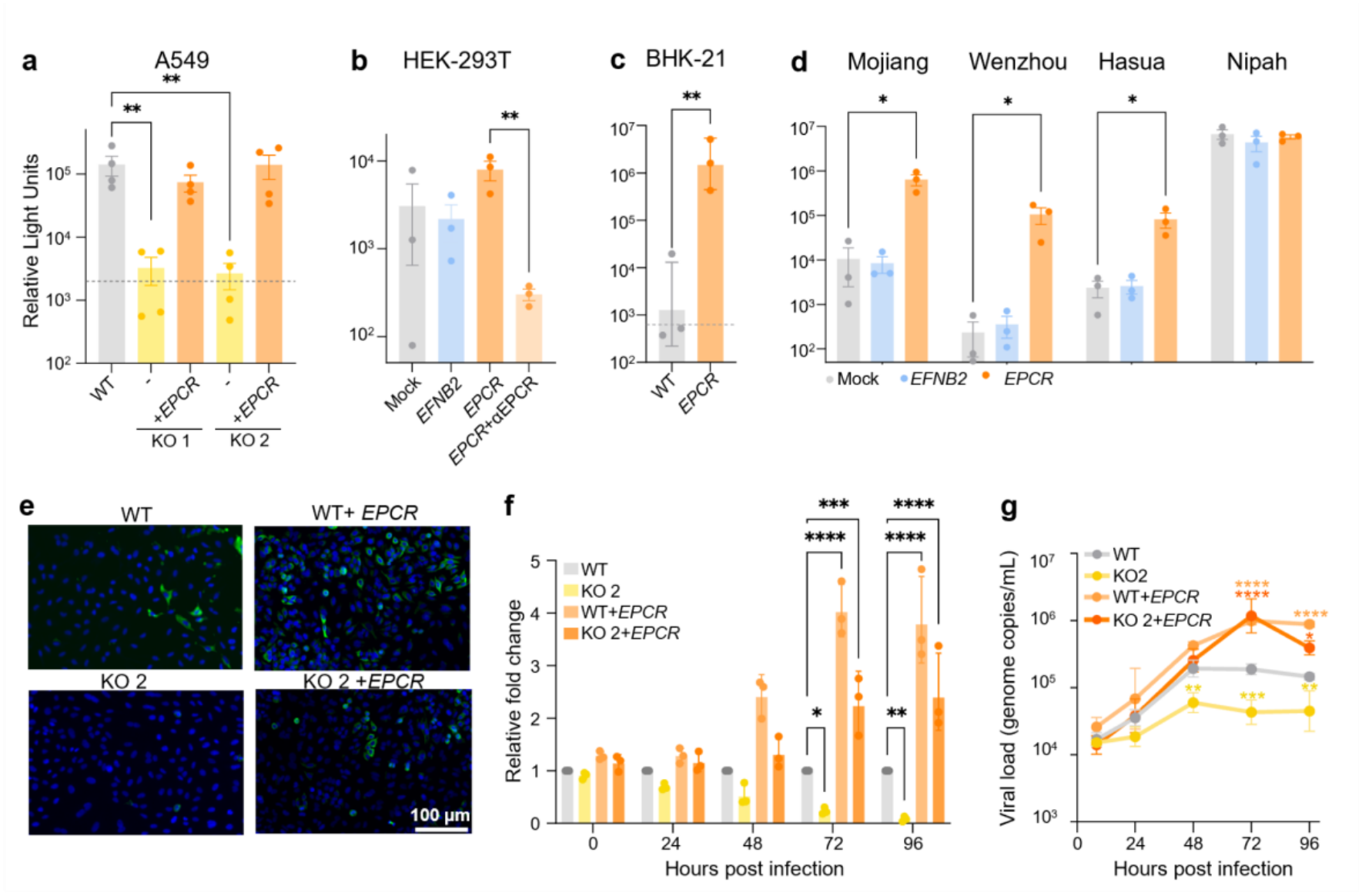
EPCR is the functional host receptor for Langya virus. **(a)** Two independent A549 cell lines with CRISPR-targeted *EPCR* mutations (KO1 and KO2) were infected with pseudotyped LayV using luciferase as a reporter compared to the parental cell line (WT); dotted line represents background luminescence. Infection was fully rescued in EPCR-complemented cell lines. Data points are shown and bars represent means ± s.e.m. from four biological replicates. **(b)** HEK293T cells transfected with plasmids encoding *EPCR* had a modest increase in pseudotyped LayV infection which could be inhibited by addition of monoclonal anti-EPCR antibody. Bars represent means ± s.e.m. from three biological replicates. P values in **(a)** and **(b)** were determined using Welch’s ANOVA followed by Dunnett’s T3 multiple comparisons test (**P < 0.01). **(c)** BHK-21 cells (WT) were refractory to infection but were highly susceptible to infection by LayV pseudotype after transduction with lentivirus encoding *EPCR*. Data points are shown and bars represent mean ± s.e.m. from three biological replicates. P values were determined using two-tailed unpaired *t*-test (**P < 0.01). **(d)** HEK293 cells were more highly infected with pseudotyped MojV, WzAaHV1, or HasV when transfected with a plasmid encoding *EPCR* relative to *EFNB2* or mock-transfected controls; note HEK293 cells endogenously express EFNB2 making them permissive to NiV infection. Data points are shown, bars represent means ± s.e.m. from three biological replicates. P values were determined using unpaired *t-*test (*P < 0.05). **(e)** A549 WT, WT+*EPCR*, KO2 and KO2+*EPCR* cells were exposed to authentic LayV and stained for LayV nucleocapsid (green) at 72 hours post infection, and counterstained with DAPI (blue). Images show one experiment representative of >6 randomly captured fields of view per condition from three independent experiments. **(f)** Wild-type A549 cells (WT), EPCR-targeted (KO 2) with (+EPCR) or without ectopic EPCR expression were infected with authentic LayV. LayV RNA levels were quantified by RT–qPCR in the supernatant of infected cells and normalized to *GAPDH* expression. Relative fold changes in viral RNA levels were calculated using the 2⁻^ΔΔCt^ method, with WT cells at the corresponding time point serving as the reference. Bars represent means ± s.e.m. from three biological replicates. Statistical analysis was performed using two-way analysis of variance (ANOVA) followed by Dunnett’s multiple comparisons test. Samples with undetectable Ct values were assigned a Ct value of 40 for subsequent statistical analysis (*P < 0.05, **P < 0.01, ***P < 0.001, and ****P < 0.0001). **(g)** Culture supernatants were collected at the indicated time points and viral RNA levels in the supernatants were extracted and quantified by RT–qPCR. Statistical analysis was performed using two-way analysis of variance (ANOVA) followed by Dunnett’s multiple comparisons test (**P < 0.01, ***P < 0.001, and ****P < 0.0001).

While pseudotyped viruses serve as experimentally tractable proxies, ideally, and where possible, receptor dependence should be confirmed by an authentic virus. Using a LayV isolate^7^, we showed LayV nucleocapsid protein was markedly enhanced in EPCR-overexpressing A549 cells compared with wildtype controls, and was significantly reduced in EPCR-deficient cells (Fig. 2e). Ectopic expression of EPCR cDNA restored LayV nucleocapsid signal in *EPCR*-knockout cells reducing the likelihood of CRISPR–Cas9 off-target effects (Fig. 2e). Accordingly, the presence of LayV RNA was reduced in *EPCR*-deficient cells compared to the WT control and elevated in EPCR-overexpressing cells (Fig. 2f, g). These data demonstrate that EPCR is essential for host infection and required for optimal authentic LayV infection.

### Cryo-EM structures of parahenipavirus G proteins and EPCRs reveal mechanisms of receptor interaction across species

To determine the mechanism of receptor interaction with parahenipavirus G proteins, we obtained cryo-EM structures of LayV and WzAaHV1 G stabilized tetramers in complex with human EPCR as well as LayV, WzAaHV1 and MojV G stabilized tetramers with *Crocidura indochinensis* (Ci) EPCR to resolutions between 2.38 and 2.51 Å (Fig. 3a-e, Supplementary Fig. 3-5, Table 1). This family of structures revealed a conserved receptor binding site for both human and Ci EPCRs across the three parahenipaviruses G, which does not overlap with the Ephrin-B2 binding site on NiV (Supplementary Fig. 6a). The LayV and WzAaHV1 structures contain one EPCR bound to each head domain, while the MojV structure shows only one EPCR bound to the tetramer with the other three sites unoccupied; however, 3D classification of particles in each dataset revealed a range of receptor occupancies for each G protein complex (Supplementary Fig. 4).

**Figure 3:**
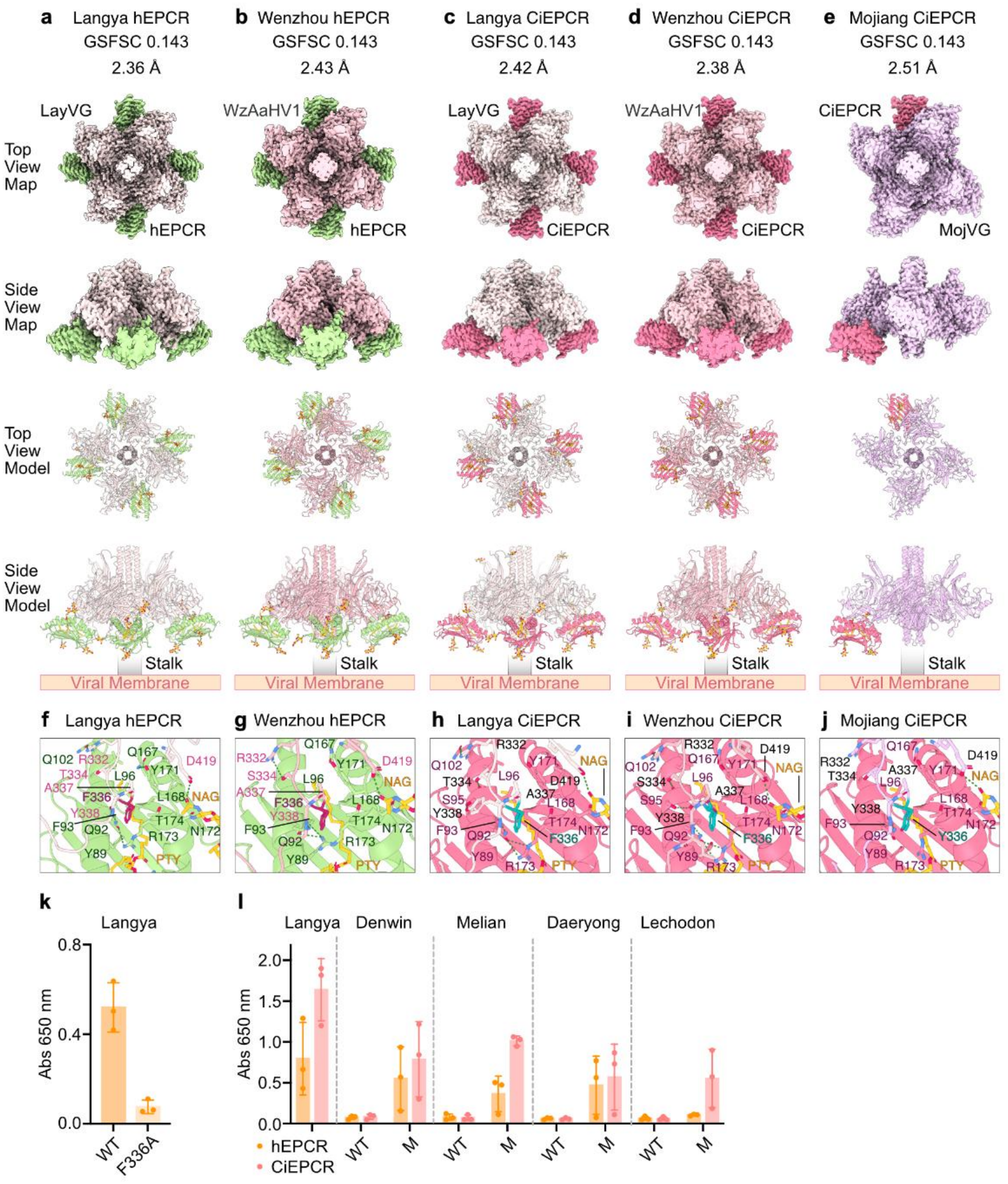
Cryo-EM density maps and models of parahenipavirus G proteins in complex with human and *Crocidura indochinensis* (Ci) EPCR orthologues reveal the mechanism of parahenipavirus binding specificity. **(a)** Cryo-EM structure of LayV G (pale pink) with human EPCR (green). **(b)** Cryo-EM structure of WzAaHV1 G (pink) with human EPCR (green). **(c)** Cryo-EM structure of LayV G (pale pink) with Ci EPCR (warm pink). **(d)** Cryo-EM structure of WzAaHV1 G (pink) with Ci EPCR (warm pink). **(e)** Cryo-EM structure of MojV (lilac) with CiEPCR (warm pink). The cryo-EM density maps and refined models are shown in top and side view for panels **(a)** to **(e)**. (**f-j)** Binding interfaces of interacting residues around G protein residue 336 for the respective parahenipavirus G proteins with their EPCRs. PTY and NAG refer to electron density for phosphatidylethanolamine and N-linked glycans respectively. **(k)** Binding assay showing that LayV F336A mutation abolished interaction to human EPCR immobilised bait. Bars represent means ± s.d.; *n*=3. **(l)** Binding assay using hEPCR or CiEPCR as an immobilised bait and wild-type (WT) or mutant (M) versions of different parahenipavirus G proteins as prey. Bars represent means ± s.d.; *n*=3.

**Table 1.** Cryo-EM data collection, refinement and validation statistics.

|  | **Langya G-Human EPCR** | **Wenzhou GHuman EPCR** | **Langya G-Ci EPCR** | **Wenzhou G-Ci EPCR** | **Mojiang G-Ci EPCR** | **Langya G-Nb 3150** | **Langya G-NGE6** |
| PDB ID | 48FL | 48FH | 48ED | 48EG | 48EK | 48FO |  |
| EMBD Map | 85135 | 85129 | 85112 | 85117 | 85118 | 85137 |  |
|---|---|---|---|---|---|---|---|
| **Data collection and processing** |  |  |  |  |  |  |  |
| Magnification | 120K | 120K | 120K | 120K | 120K | 120K | 105k |
| Voltage (kV) | 300 kV | 300 kV | 300 kV | 300 kV | 300 kV | 300 kV | 300 kV |
| Electron exposure (e–/Å<sup>2</sup>) | 50.0 | 49.9 | 50.5 | 50.5 | 50.5 | 51.0 | 60.0 |
| Defocus range (µm) | -0.6 to -2.0 | -0.6 to -2.0 | -0.6 to -2.0 | -0.6 to -2.0 | -0.6 to -2.0 | -0.6 to -2.0 | -0.8 to -2.6 |
| Pixel size (Å) | 0.639 | 0.639 | 0.639 | 0.639 | 0.639 | 0.639 | 0.827 |
| Symmetry imposed | C4 | C4 | C4 | C4 | C1 | C4 | C4 |
| Initial particle images (no.) | 13,733,615 | 425,398 | 566,886 | 608,577 | 736,716 | 1,056,781 | 762,127 |
| Final particle images (no.) | 377,512 | 152,773 | 52,842 | 138,897 | 178,893 | 77,352 | 164,621 |
| Map resolution (Å) | 2.36 | 2.43 | 2.42 | 2.38 | 2.51 | 2.47 | 3.02 |
| FSC threshold | 0.143 | 0.143 | 0.143 | 0.143 | 0.143 | 0.143 | 0.143 |
| Map resolution range (Å) | 2.11-14.8 | 1.86-4.96 | 1.86-25.0 | 1.86-5.82 | 1.86-5.68 | 1.86-7.2 | - |
| **Refinement** |  |  |  |  |  |  |  |
| Initial model used (PDB code) | 8VWP, 7OKS | 8VWP, 7OKS | 8VWP, 7OKS | 8VWP, 7OKS | 8VWP, 7OKS | 8VWP | ModelAngelo: LayV G, Alphafold: NGE6 Fab |
| Model resolution (Å) | 2.60 | 2.50 | 2.50 | 2.50 | 2.70 | 2.70 | 3.54 |
| FSC threshold | 0.5 | 0.5 | 0.5 | 0.5 | 0.5 | 0.5 | 0.5 |
| Map sharpening *B* factor (Å<sup>2</sup>) | -25 | -30 | -25 | -25 | -25 | -25 |  |
| Model composition |  |  |  |  |  |  |  |
| Non-hydrogen atoms | 21415 | 21224 | 21867 | 21468 | 17072 | 18840 | 22636 |
| Protein residues | 2660 | 2656 | 2712 | 2700 | 2179 | 2484 | 2936 |
| Ligands | 36 | 36 | 44 | 40 | 11 | 0 | NAG: 4 |
| *B* factors (Å<sup>2</sup>) |  |  |  |  |  |  |  |
| Protein: min-max (avr) | 22.7-157 (66.1) | 36.2-155 (77.0) | 21.6-157 (60.4) | 30.0-170 (78.3) | 19.3-146 (64.5) | 14.0-145 (64.9) |  |
| Ligand: | 20.0 – 54.6 (36.6) | 42.6 – 140 (95.2) | 34.3 – 137 (72.5) | 46 – 130 (88.2) | 25.1 – 94.8 (55.4) | N/A |  |
| R.m.s. deviations |  |  |  |  |  |  |  |
| Bond lengths (Å) | 0.003 | 0.006 | 0.002 | 0.002 | 0.002 | 0.002 | 0.008 |
| Bond angles (°) | 0.540 | 0.486 | 0.473 | 0.485 | 0.411 | 0.449 | 1.059 |
| Validation |  |  |  |  |  |  |  |
| MolProbity score | 1.10 | 1.14 | 1.27 | 1.09 | 1.18 | 1.07 | 1.31 |
| Clashscore | 3.07 | 3.51 | 4.82 | 3.04 | 3.39 | 2.80 | 2.11 |
| Poor rotamers (%) | 0.35 | 0.88 | 0.00 | 0.22 | 0.80 | 0.19 | 0 |
| Ramachandran plot |  |  |  |  |  |  |  |
| Favored (%) | 98.3 | 98.2 | 97.9 | 98.4 | 97.8 | 98.1 | 95.35 |
| Allowed (%) | 1.68 | 1.83 | 2.08 | 1.64 | 2.23 | 1.95 | 4.65 |
| Disallowed (%) | 0.00 | 0.00 | 0.00 | 0.00 | 0.00 | 0.00 | 0 |

Engagement of EPCR across all three parahenipavirus G proteins is driven by four binding loops consisting of residues 302-315, 332-345, 370-373 and 419-426. A key feature across these structures is the insertion of the residue 336 sidechain (Phe or Tyr) into the hydrophobic lipid binding groove of EPCR, with density consistent with the phospholipid phosphatidylethanolamine (PTY) being present in this groove for both human and Ci EPCRs (Fig. 3f-j). The a1 helix of the EPCR sits between the 302-315 and 332-345 binding loops, while the a2 helix is positioned between residue 336 and the 419-426 binding loop. An N-linked glycan (NAG) at position 172 on the EPCR a2 helix interacts with D419 of the parahenipaviruses head domain in all five structures (Supplementary Fig. 6b-f).

The buried surface area (BSA) of the EPCR at the interface is broadly similar across all five complexes, ranging from 800 Å^2^ on the WzAaHV1-human EPCR to 1048 Å^2^ on the LayV-Ci EPCR (Supplementary Tables S3-S8). In general, the interfaces are slightly larger for the Ci EPCR complexes than for the human EPCRs complexes. Smaller contributions to the interface of approximately 85 Å^2^ are made by the interactions of the parahenipavirus G proteins with the PTY and NAG of the EPCR. Approximately 22-25% of the total BSA is contributed by the hydrophobic pockets surrounding residue 336 in the lipid binding groove (Fig. 3f-j). Directly contacting residue 336 in this groove are the conserved EPCR residues Y89, Q92, L96, R173 and T174. R173 on the EPCR a2 helix forms a “clamp” across the lipid binding groove through its hydrogen bond with Q92. While Y171 does not directly contact residue 336, it stacks against the neighboring A337, forming an important hydrophobic interaction conserved across all five structures (Fig. 3f-j). Remarkably, substitution of F336Y in MojV G protein had no impact on the conformation of the EPCR binding groove, with the tyrosine hydroxyl accommodated between Y89, F93 and the aliphatic chain of PTY without altering the positioning of these residues from the LayV - CiEPCR complex. We validated the LayV-human EPCR structure, by demonstrating that mutating the phenylalanine in LayV G protein at position 336 which inserted into the groove formed by two alpha-helices in EPCR abolished binding activity (Fig. 3k, Supplementary Fig. 7a).

Further contributing to the interfaces are networks of hydrogen bonds and salt bridges (Supplementary Fig. 6b-k, Supplementary Tables S3-S7). The salt bridge between the EPCR residue R98 and parahenipavirus D315 and a hydrogen bond between EPCR Q92 and parahenipavirus Y338 are conserved across all five complex interfaces. In addition, hydrogen bonds with R332 are also present in all except for the WzAaHV1-human EPCR complex. However, these networks do vary considerably among the individual structures (involving anywhere from 5-10 EPCR residues) and likely contribute to differences in binding affinity and infection ability among the parahenipaviruses for different host species.

Driving the difference in bonding networks are highly polymorphic regions between human EPCR and CiEPCR sequences on and underneath a1 helix which interact with the 302-315 and 370-373 binding loops on parahenipaviruses G. This includes substitutions from human to CiEPCR residues Y40N, H24Q, L91Q, G95S which directly impact hydrogen bonding between the human and Ci structures (Supplementary Fig. 6g-k). In particular, the substitution of L91Q combined with S88L allows additional hydrogen bonds and hydrophobic interactions to be formed in the CiEPCR complexes. Together these two substitutions nearly double the BSA that these residues contribute to the interface in the CiEPCR complexes.

Determining the structural requirements of EPCR binding is important for sequence-based virus surveillance of the wider parahenipaviruses and quantifying zoonotic risk. In this context, understanding which mutations in parahenipavirus G proteins would minimally be required to convert a virus unable to bind human EPCR into one that can is important to establish. To investigate this, we used our Langya G complex structure and sequence alignments to identify important residues permitting EPCR binding. We showed that five mutations in the non-EPCR binding parahenipaviruses, when mutated to the equivalent residues in LayV, were sufficient to confer both human and shrew EPCR binding to DewV, MeliV, and DARV (Fig. 3l and Supplementary Fig. 7 b-i). These data provide a structural basis for EPCR usage by parahenipaviruses and demonstrate that as few as five mutations can confer human EPCR usage in parahenipaviruses that do not use this receptor.

### Rational design of binders targeting receptor binding interface on LayV G protein

To design *de novo* nanobody binders targeting the EPCR binding footprint on the LayV G protein we used a computationally driven design pipeline with a nanobody scaffold to select ten nanobodies (numbered 3149 to 3158) (Supplementary Table S1). A second set of ten nanobodies were designed that target the hydrophobic pocket close to the orthologous Ephrin-B2 binding site on other henipavirus G proteins (3159 to 3168) (Supplementary Table S1). We measured binding affinities using biolayer interferometry and selected four with *K*_D_s between 18 to 34 nM (Fig. 4a, Supplementary Fig. 8a, Supplementary Table S2). Two nanobodies (Nb)3154 and especially Nb3150 blocked LayV G receptor engagement with human EPCR using a FRET-based assay (Fig. 4b, Supplementary Fig. 8b), and also showed activity with WzAaHV1 and shrew EPCR (Supplementary Fig. 8c).

**Figure 4:**
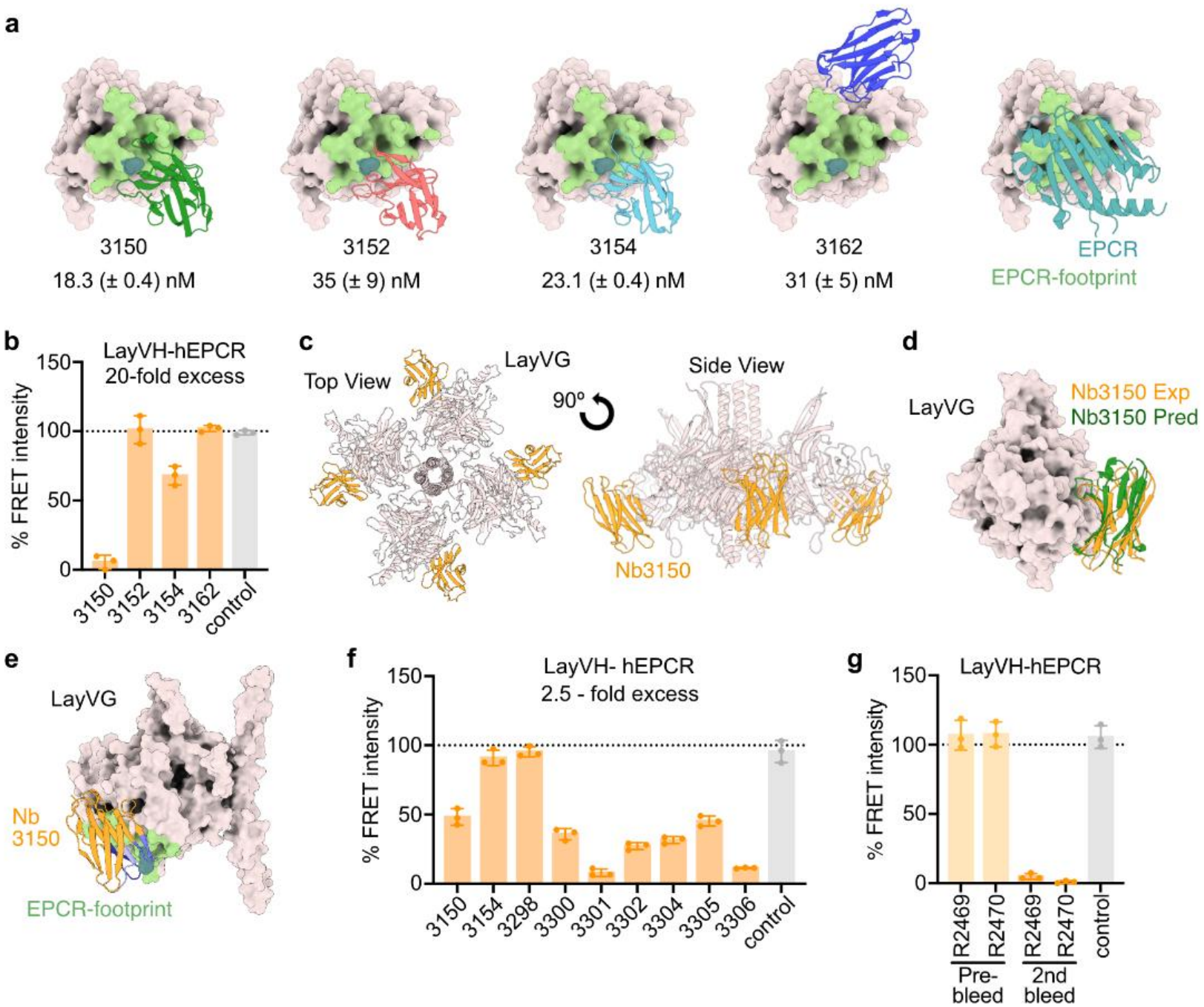
Rationally-designed anti-LayV nanobodies block complex formation. **(a)** Predicted docking poses of nanobodies binding LayV G with human EPCR binding site highlighted in light green and Phe 336 in teal. Measured equilibrium dissociation constants using BLI are shown. **(b)** Nb3150 potently blocked LayV-hEPCR using a FRET-based binding assay. **(c)** Co-complex structure of Nb3150 (gold) bound to LayV G (light pink). **(d)** Predicted (green) versus experimental (gold) structures of Nb3150 on the LayV G protein head domain (light pink). **(e)** Nb3150 binding site on the LayV G protein overlaps with the human EPCR binding footprint (light green) and residue 336 (dark teal) **(f)** Optimized sequence variants of Nb3150 (numbered 3298 to 3306) contained some nanobodies with improved receptor blocking activity. **(g)** Purified rabbit anti-LayV immune serum potently inhibited LayV G protein binding to human EPCR. FRET intensity was defined as 100% in the absence of treatment. Bars represent mean ± s.d. from three independent experiments.

We determined the cryo-EM structure of Nb3150 bound to LayV G tetramer (Fig. 4c, Table 1, Supplementary Table S8) which closely matched the computational design prediction (Fig. 4d, Supplementary Fig. 8d), and occludes the EPCR binding site (Fig. 4e). To further improve binding affinities, we used our family of parahenipavirus G-EPCR co-complex structures to design ten variants of Nb3150 (numbered 3297 to 3306) (Supplementary Table S1). All but one of the expressed variants bound LayV G protein (Supplementary Fig. 8e,f, Supplementary Table S2) with two: Nb3031 and Nb3036 exhibiting improved receptor binding inhibition (Fig. 4f, Supplementary Fig. 8g).

We immunised two rabbits with LayV G tetramer to elicit polyclonal antisera. We demonstrated that these sera could potently inhibit receptor binding by LayV G protein (Fig. 4g), and showed potent cross-reactivity with WzAaHV1 and MojV head domains (Supplementary Fig. 8h,i). These data are consistent with the structures of the viral G proteins with EPCR and provide a framework for the rational *de novo* design of neutralising therapeutic agents.

### A neutralising human-derived antibody targets the EPCR receptor binding site

The co-complex structure of the LayV G protein with its receptor and the development of pseudotyped virus infection assays permits the design and testing of vaccines and therapeutics. To identify human antibodies targeting LayV G, we screened a naïve human single-chain variable fragment (scFv) phage display library through three sequential rounds of enrichment (Fig. 5a). Individual clones were sequenced and reformatted as full-length human IgGs for recombinant expression. One novel antibody of interest, designated NGE6, demonstrated binding to LayV G by indirect ELISA (Fig. 5b). Notably, binding was completely abolished by the F336A substitution in LayV G, suggesting that the NGE6 epitope may overlap the EPCR-binding site (Fig. 5b).

**Figure 5:**
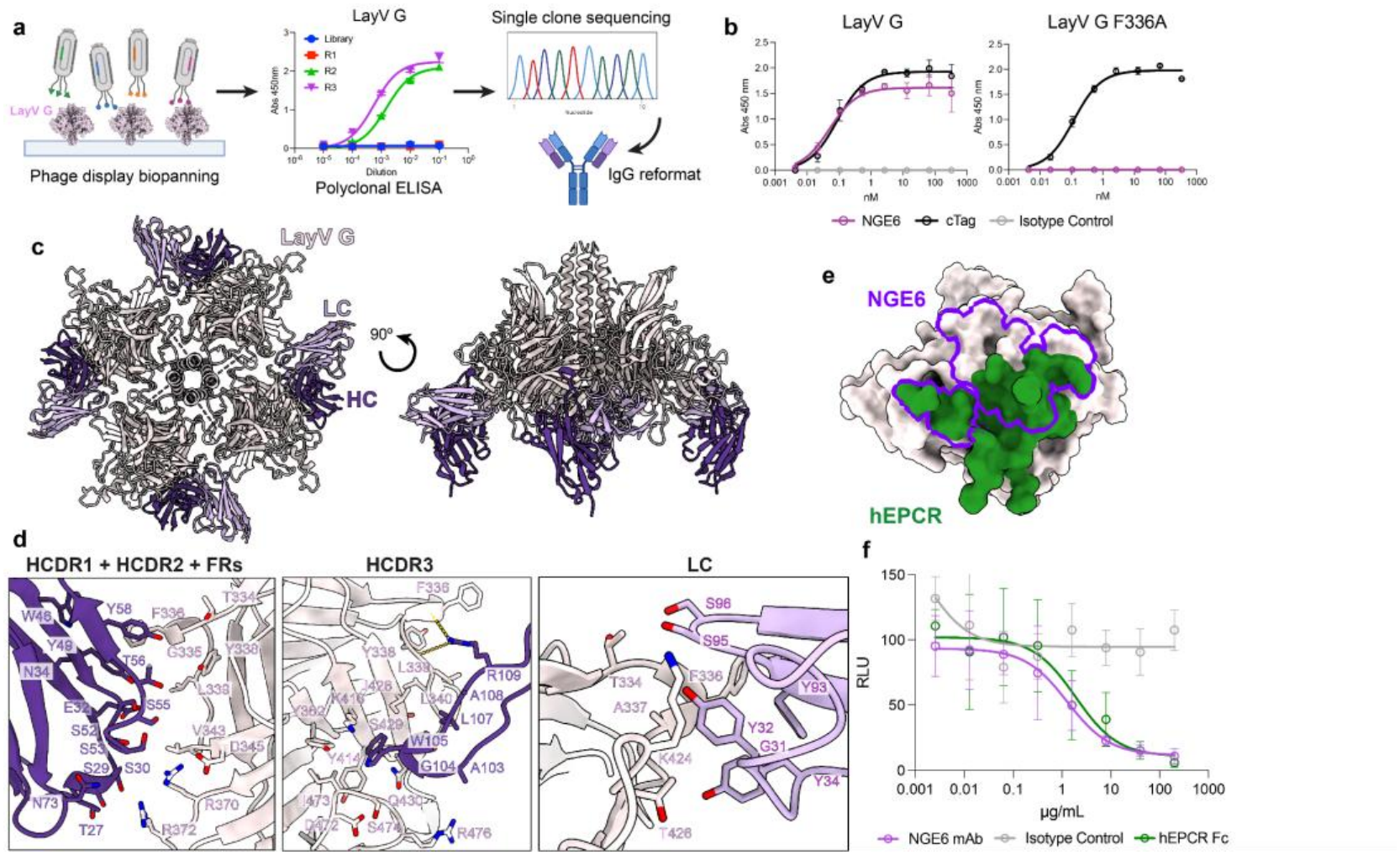
A human neutralising antibody competes with the EPCR site on LayV G. **(a)** Phage display biopanning workflow for the identification of a human ScFv with binding specificity to LayV G. **(b)** Indirect ELISAs of NGE6 mAb against LayV G or LayV G F336A mutant. cTag specific antibody and non-specific isotype antibody were included as controls. Data points represent mean ± s.d.; *n*=2. **(c)** Cryo-EM structure of NGE6 Fab (HC dark purple, LC light purple) bound to LayV G tetramer (light pink) shown in ribbon form. (**d)** Binding interfaces of relevant HC and LC regions with LayV G. Side chains of interacting amino acids displayed in stick form. **(e)** Structural superposition of the hEPCR binding footprint (green) and NGE6 epitope (purple) on LayV G head domain. **(f)** Humanised NGE6 mAb was able to effectively neutralise infection of HEK293T cells transfected with a plasmid encoding human EPCR by LayV pseudoviruses. hEPCR Fc and an isotype-matched control antibody were included as controls. Data points represent mean normalised to virus-only signal, designated as 100% entry ± s.d.; *n* ≥ 4.

To define the molecular basis of recognition, we determined the cryo-EM structure of the NGE6 Fab-LayV G complex at 3.0 Å resolution (Fig. 5c, Supplementary Figure 9, Table 1). NGE6 recognises the LayV G head domain, with four Fab-binding sites distributed across the tetrameric assembly. The antibody engages LayV G through an extensive interface involving both the heavy (HC) and light (LC) chains, each contributing approximately 653 Å² and 351 Å² of BSA, respectively. NGE6 HC recognition is dominated by CDRH3 residues W105, L107 and R109, with R109 forming hydrogen bonds with the backbone carbonyl groups of LayV G F336 and Y338 (Fig. 5d). Notably, W105 contributes approximately 205 Å² of BSA, representing a substantial proportion of the HC interface. Additional interactions are mediated by CDRL1 and CDRL3, involving LayV G residues F336, K424 and T426 (Fig. 5d). A complete set of interacting residues is provided in Supplementary Table S9.

Consistent with the loss of binding observed for the F336A mutant, F336 contributes substantially to both the HC and LC interfaces. Indeed, structural superposition of the NGE6- and EPCR-bound LayV G complexes revealed considerable overlap between their binding footprints (Fig. 5e), suggesting that NGE6 may inhibit viral entry by sterically interfering with receptor engagement.

To investigate this, we assessed the neutralisation capacity of NGE6 mAb in a pseudovirus neutralisation assay. Here, lentiviruses expressing LayV F and G glycoproteins were incubated with NGE6 and assessed for entry inhibition into HEK293T target cells overexpressing human EPCR. We observed that NGE6 mAb was able to neutralise LayV pseudoviruses with an IC_50_ of 1.3 μg/mL, similar to that of an Fc-tagged hEPCR decoy receptor (IC_50_ = 1.9 μg/mL) (Fig. 5f). Collectively, these findings provide further functional support for EPCR-mediated LayV entry and demonstrate that the receptor-binding site of LayV G represents a target for human neutralising antibodies.

## Discussion

EPCR is expressed on a range of different tissue types in humans including vascular endothelial cells in many organs (heart, lung, liver and kidneys), and cells of the haematopoetic lineage consistent with the known systemic pathology of LayV infections which affects multiple organs including the immune system (leukopenia), impairing liver, and, less frequently, kidney function^7^. The demonstration that human EPCR can function as an entry receptor for MojV strengthens the possibility that MojV was responsible for the deaths of three miners in China^8^. Although MojV was originally identified in anal swabs from rats (*Rattus tanezumi*), we did not observe any direct binding of MojV G protein to the rat (*Rattus norvegicus*) EPCR orthologue. We provide a molecular explanation for species tropism by showing direct protein interactions between shrew EPCR orthologues and the G protein from several parahenipaviruses. Unlike henipaviruses such as Nipah and Hendra which are perceived as localised threats due to the distribution of their fruit bat reservoirs, shrews are distributed throughout much of the globe: Eurasia, Africa, and North America and are an underestimated zoonotic virus reservoir^23^. Shrews are nocturnal and reclusive making human-shrew interactions rare, but our finding that the cat EPCR orthologue, a companion animal which commonly preys on shrews^24^, also interacted with parahenipavirus G proteins provides a potential transmission chain to humans. We showed that a subclade of parahenipaviruses that included DewV, MeliV, and GAKV did not interact with either human or shrew EPCR suggesting they use a different entry receptor; however, we showed that as few as five amino acid mutations were needed to regain binding activity by a non-EPCR binder. Parahenipaviruses isolated in Europe (North East Germany: HasV)^16^ and East Africa (Sierra Leone: COHV-1) were pre-adapted to bind human EPCR, an important finding for quantifying zoonotic virus spillover risk in regions outside of Asia.

We obtained a family of structures of LayV and WzAaHV1 G proteins in complex with human and *C.indochinensis* EPCRs, allowing direct comparisons between species. In general, there are more extensive hydrogen bonding networks present in the shrew complex interfaces, but EPCR-binding parahenipavirus G proteins all share the insertion of an aromatic residue sidechain (Phe-336 in LayV) into a conserved hydrophobic pocket within the lipid binding groove of the EPCR. These interfaces are stabilized by an important salt bridge R98-D315, hydrogen bond Q92-Y338 and a more variable network of hydrogen bonds and hydrophobic interactions resulting from EPCR and viral sequence polymorphisms. Notably, LechV has a valine at F336 position which may explain its lack of EPCR binding activity.

The identification of the entry receptor and structural characterisation of the interaction interface provide an accessible experimental framework using pseudotyped viruses to develop and test vaccines and rationally-designed therapeutics for a subclade of *Parahenipaviruses* including LayV and MojV. The identification of a receptor for LayV has helped overcome the challenges presented by the difficulties in culturing LayV and lack of a suitable animal model. This discovery will be instrumental in elucidating viral tissue tropism and disease pathogenesis, as well as evaluating the efficacy of potential antiviral countermeasures. Here, we demonstrate how this advance can be used to rapidly design *de novo* nanobody binders and select humanised antibodies that block the receptor interaction and neutralise virus infection. Together, these data contribute to a basic molecular understanding of host cell entry by this family of viruses and increase preparedness for future zoonotic spillover events.

## Supplementary Information

**Supplementary Figure 1:**
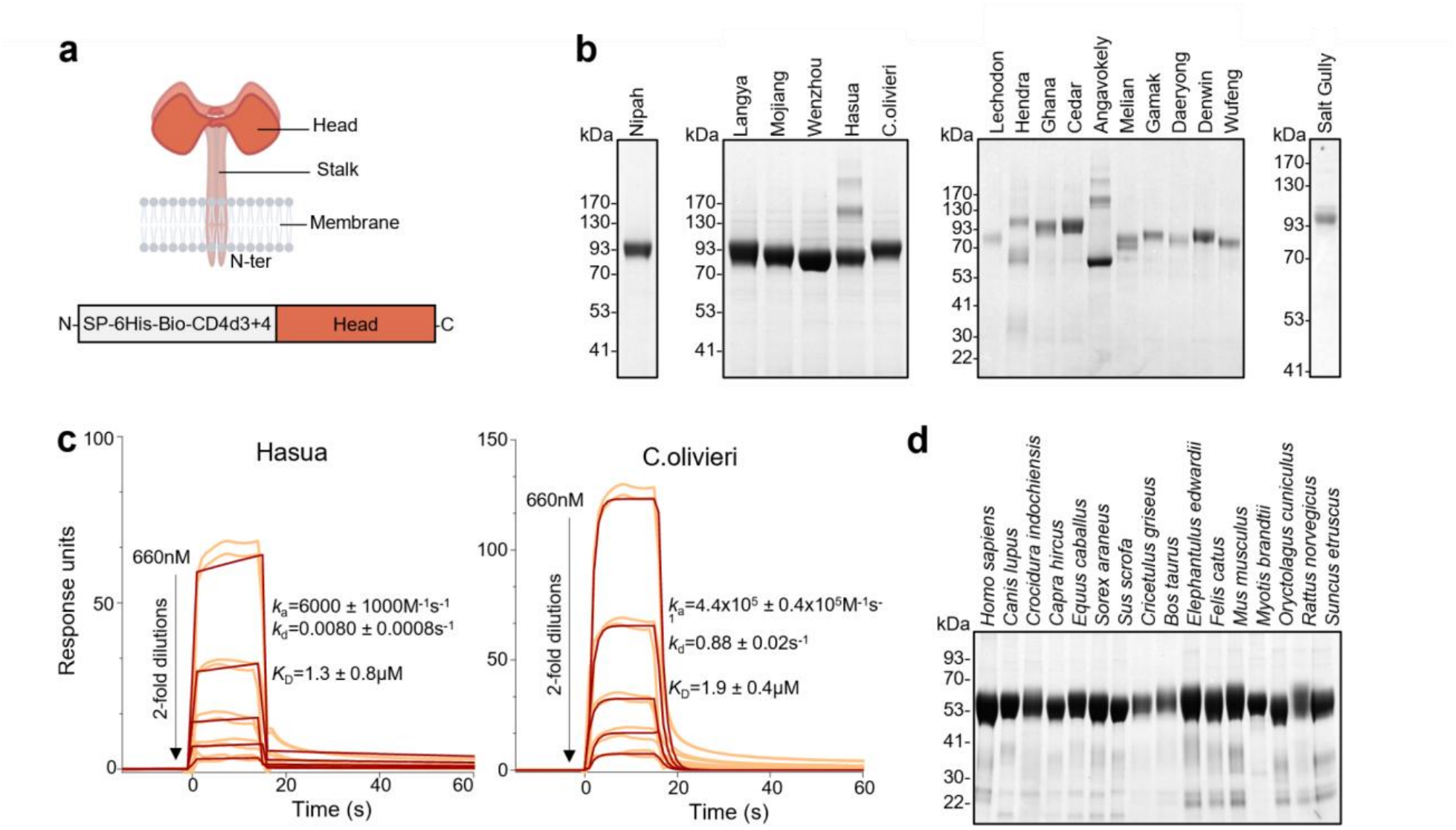
A human receptor discovery platform identifies EPCR as a candidate receptor for Langya virus G protein. **(a)** Schematic of parahenipavirus G proteins which are a disulfide-bonded tetrameric type 2 membrane protein consisting of an N-terminal cytoplasmic domain, transmembrane region, stalk, and globular head. A protein expression plasmid designed for type 2 membrane proteins that included a signal peptide and N-terminal tags including a 6-his tag for purification, an enzymatically biotinylatable tag and rat Cd4 domains 3+4 followed by the head region. (**b**) Recombinant soluble head regions of henipavirus and parahenipavirus G proteins were expressed, purified, resolved under reducing conditions by SDS-PAGE, and stained with Coomassie Brilliant Blue. **(c)** Biophysical analysis of HasV and COHV-1 G protein-human EPCR interaction using SPR. The EPCR ectodomain was injected over immobilised virus G proteins; data from a representative experiment (two biological replicates) are shown. Binding data (orange lines; two technical replicates) were fitted to a 1:1 binding model (red lines). **(d)** The entire ectodomains of EPCR from the named mammalian species were expressed as recombinant soluble proteins, purified, resolved under reducing conditions by SDS-PAGE, and stained with Coomassie Brilliant Blue.

**Supplementary Figure 2:**
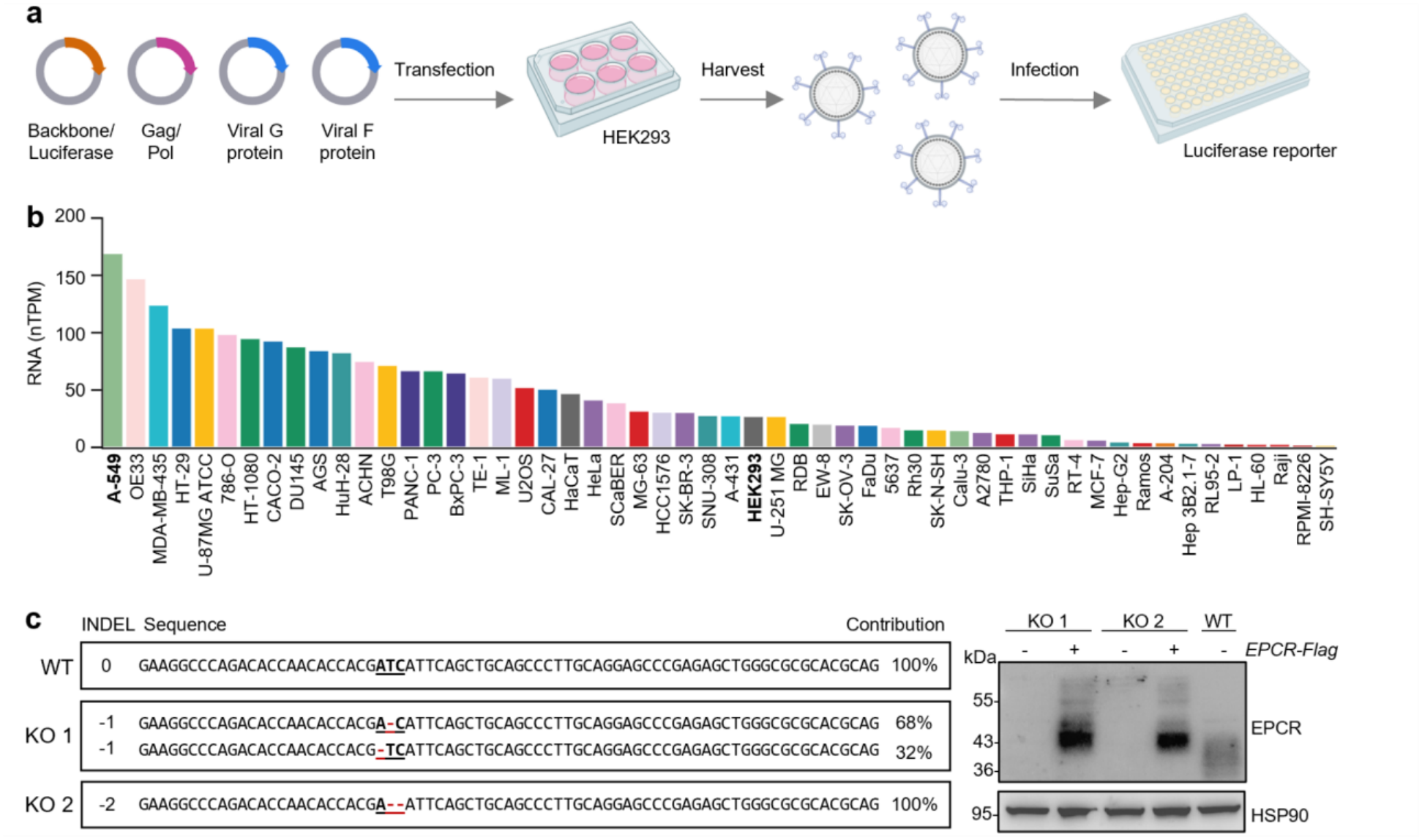
EPCR is the host receptor for Langya virus. **(a)** Schematic illustrating pseudotyping using the HIV-1 lentivirus system. HEK293T cells were co-transfected with four plasmids encoding: backbone/reporter luciferase, HIV-1 Gag, Pol (packaging), and both henipavirus F and G virus glycoproteins. Pseudotyped lentivirus virions were harvested and then used in subsequent infection assays using the luciferase activity. **(b)** Quantification of *EPCR* transcripts in named common cell lines retrieved from Human Protein Atlas database (https://www.proteinatlas.org/). **(c)** Left panel: genotyping of two (KO1 and KO2) single-cell-derived clonal *EPCR*-KO using sgRNAs in A549 cells. Sequence alignment of the *EPCR* genomic region from two independent CRISPR/Cas9-edited clones showing deletions (red) predicted to cause frame-shifting loss-of-function alleles relative to the wild-type (WT) sequence. Right panel: western blot showing successful loss of EPCR protein from *EPCR*-targeted cell lines and complementation by lentiviral transduction. HSP90 total protein levels were used as loading controls.

**Supplementary Figure 3:**
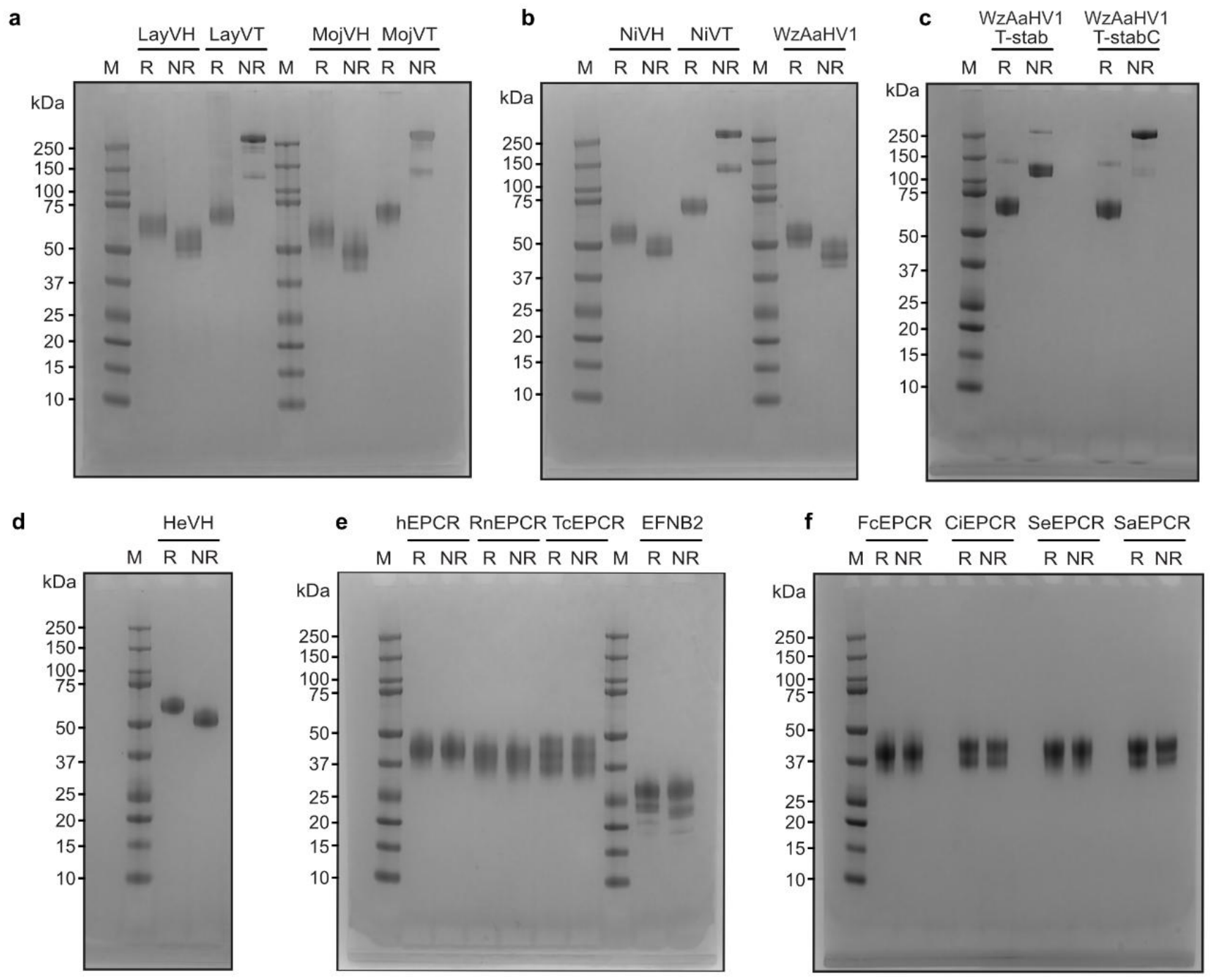
Parahenipavirus head and tetramer domains and EPCR protein expression for cryo-EM, BLI and FRET. **(a)** Coomassie-stained SDS-PAGE of purified LayV head domain (LayVH; predicted Mr = 55.8 kDa), LayV tetramer (LayVT; predicted Mr = 260.6 kDa), MojV head domain (MojVH; predicted Mr = 55.4 kDa) and MojV tetramer (MojVT; predicted Mr = 263.3 kDa). **(b)** Coomassie-stained SDS-PAGE of purified NiV head domain (NiVH; predicted Mr = 59.5 kDa), NiV tetramer (NiVT; predicted Mr = 238 kDa) and WzAaHV1 head domain (WzAaHV1; predicted Mr = 53.1 kDa). **(c)** Coomassie-stained SDS-PAGE of purified WzAaHV1 tetramer stabilised (WzAaHV1 T-stab; predicted Mr = 261.9 kDa) and WzAaHV1-tetramer stabilised-C (WzAaHV1 T-stabC; predicted Mr = 261.6 kDa). **(d)** Coomassie-stained SDS-PAGE of purified HeV head domain (HeVH, predicted Mr = 51.6 kDa). **(e)** Coomassie-stained SDS-PAGE of purified human EPCR (hEPCR; predicted Mr = 24 kDa), *Rattus norvegicus* EPCR (RnEPCR; predicted Mr = 23.8 kDa), *Tupaia chinensis* EPCR (TcEPCR; predicted Mr = 24.5 kDa) and Ephrin-B2 (EFNB2; predicted Mr = 20 kDa). **(f)** Coomassie-stained SDS-PAGE of purified *Felis catus* EPCR (FcEPCR; predicted Mr = 24.1 kDa), *Crocidura indochiensis* EPCR (CiEPCR; predicted Mr = 24.3 kDa), *Sorex araneus* EPCR (SaEPCR; predicted Mr = 23.9 kDa) and *Suncus etruscus* EPCR (SeEPCR; predicted Mr = 24.2 kDa). All SDS-PAGE had proteins loaded at 2 μg and resolved under reducing (R) and non-reducing (NR) conditions. Molecular mass ladders (M) are labelled.

**Supplementary Figure 4:**
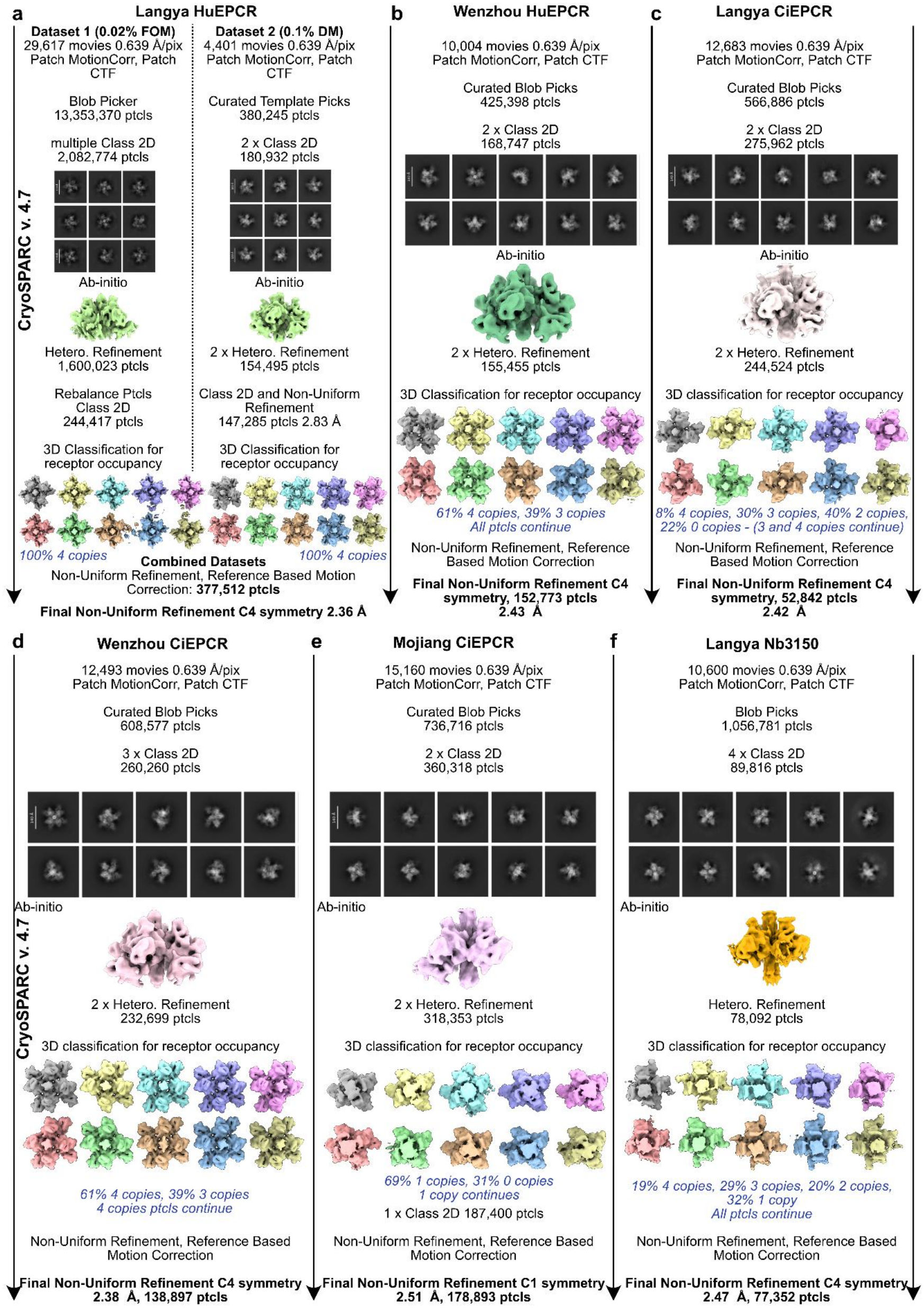
Cryo-EM data processing workflow for Parahenipavirus complexes. Stages of data processing shown for **(a)** Langya Human EPCR **(b)** Wenzhou Human EPCR **(c)** Langya Ci EPCR **(d)** Wenzhou Ci EPCR **(e)** Mojiang Ci EPCR **(f)** Langya Nanobody 3150.

**Supplementary Figure 5:**
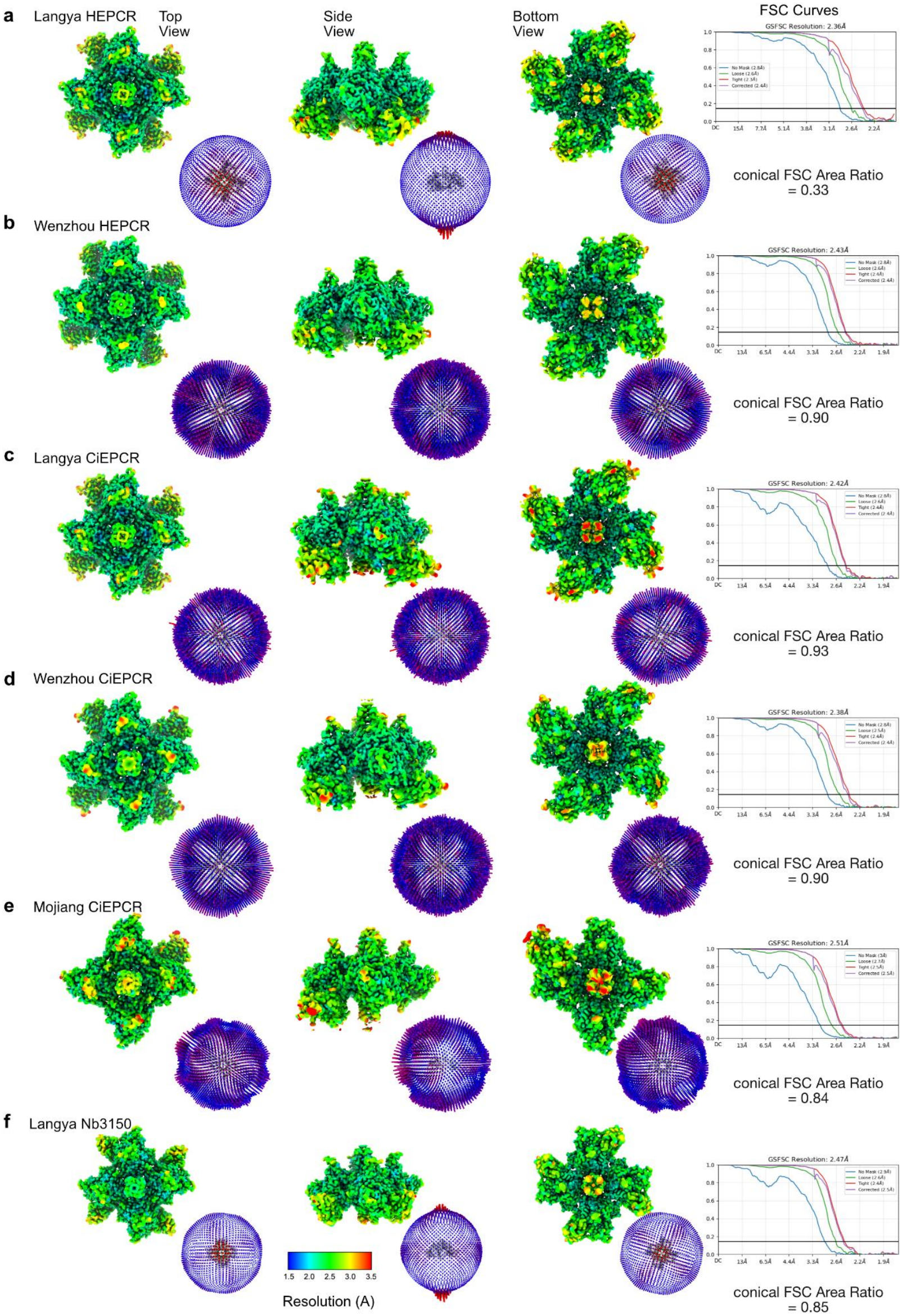
Cryo-electron microscopy local resolution maps. EMReady processed maps coloured by local resolution, Viewing direction distribution of particles and FSC curves shown for **(a)** Langya Human EPCR **(b)** Wenzhou Human EPCR **(c)** Langya Ci EPCR **(d)** Wenzhou Ci EPCR **(e)** Mojiang Ci EPCR **(f)** Langya Nanobody 3150. Highest resolution areas are coloured blue (1.5 Å) and lowest resolution areas are coloured red (3.5 Å and above). FSC curves are shown alongside each map.

**Supplementary Figure 6:**
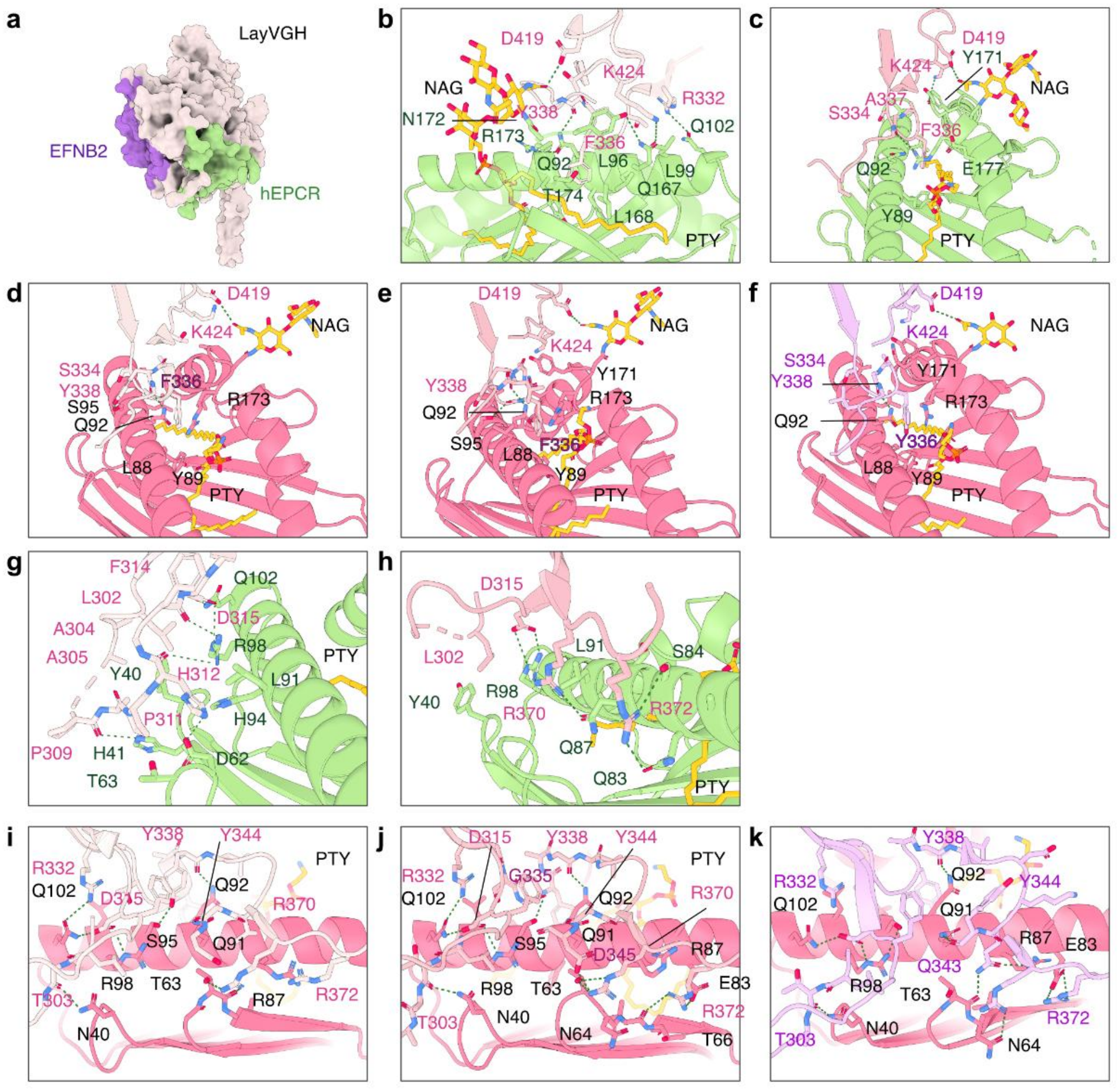
Structural analysis of parahenipavirus G proteins in complex with human and *Crocidura indochinensis* (Ci) EPCRs. **(a)** LayV G protein head domain (light pink) shown with the human EPCR binding footprint (light green) and the NiV equivalent Ephrin-B2 binding site (purple). EPCR binding groove shown with phosphatidylethanolamine lipid, N-linked glycan and parahenipavirus binding loops 332-345 and 419-426 for complexes: **(b)** LayV Hu EPCR **(c)** WzAaHV1 Hu EPCR **(d)** LayV Ci EPCR **(e)** WzAaHV1 Ci EPCR **(f)** MojV Ci EPCR. EPCR a1 helix shown with parahenipavirus G protein binding loops for complex: **(g)** LayV Hu EPCR **(h)** WzAaHV1 Hu EPCR **(i)** LayV Ci EPCR **(j)** WzAaHV1 Ci EPCR **(k)** MojV Ci EPCR. Human EPCR is coloured green, Ci EPCR in warm pink. LayV in light pink, WzAaHV1 in pink, MojV in lilac.

**Supplementary Figure 7:**
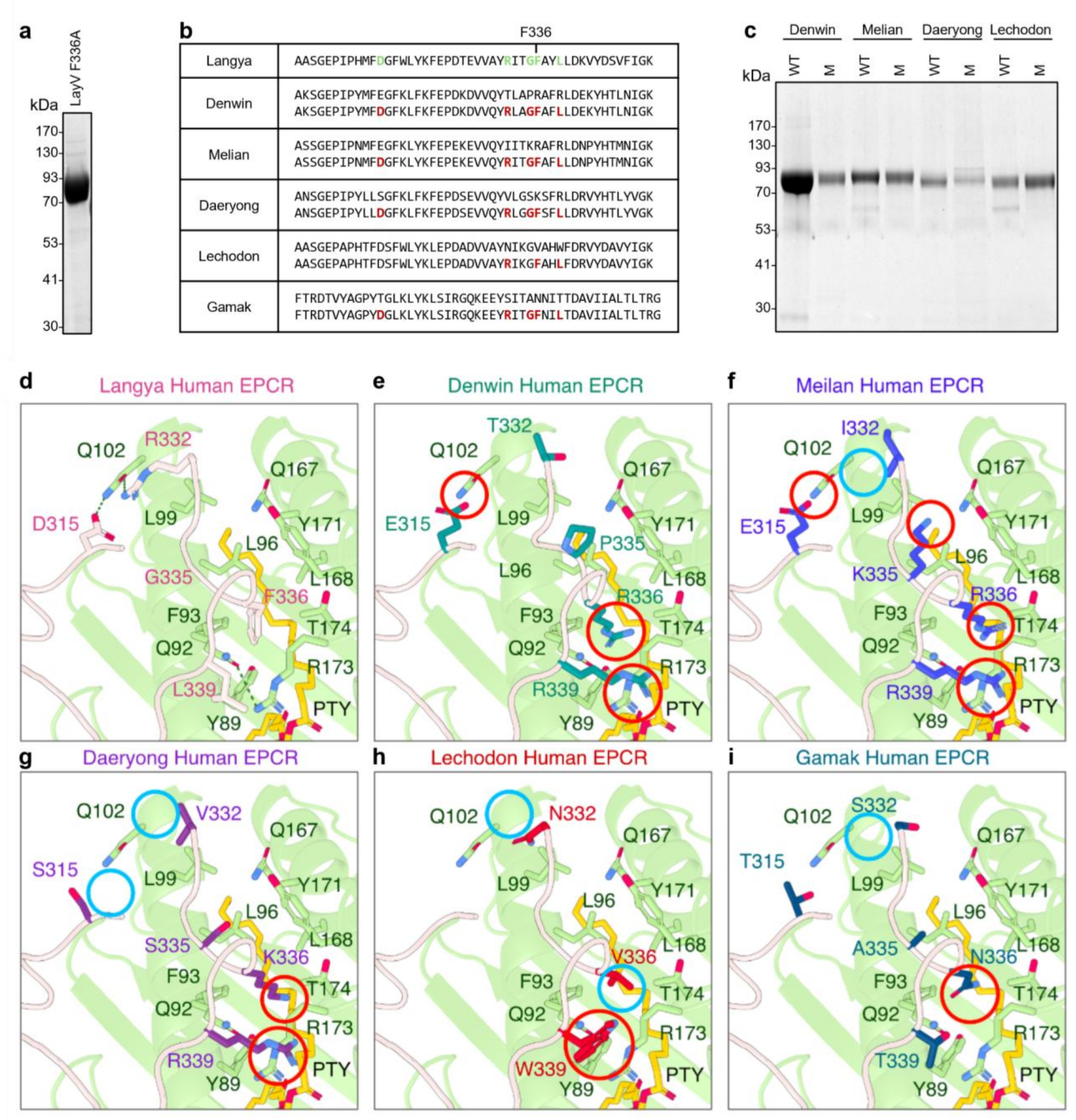
Structure-guided selection of amino acids that convert parahenipaviruses G proteins from non-binders into human EPCR binders. **(a)** Recombinant soluble head region of LayV F336A mutant G proteins was expressed, purified, resolved under reducing conditions by SDS-PAGE, and stained with Coomassie Brilliant Blue. **(b)** Table showing the original LayV sequence from A303-K351 and the mutations made in the different parahenipaviruses to convert EPCR non-binders to binders. **(c)** Recombinant soluble head regions of wild-type and mutant parahenipavirus G proteins were expressed, purified, resolved under reducing conditions by SDS-PAGE, and stained with Coomassie Brilliant Blue.Interfacing residues shown for **(d)** The Langya-human EPCR structure whose mutations cause clashes (red circles) or loss of interaction (blue circles) in the non-EPCR binding parahenipaviruses: **(e)** Denwin, **(f)** Meilan, **(g)** Daeryong, **(h)** Lechodon, and **(i)** Gamak.

**Supplementary Figure 8.**
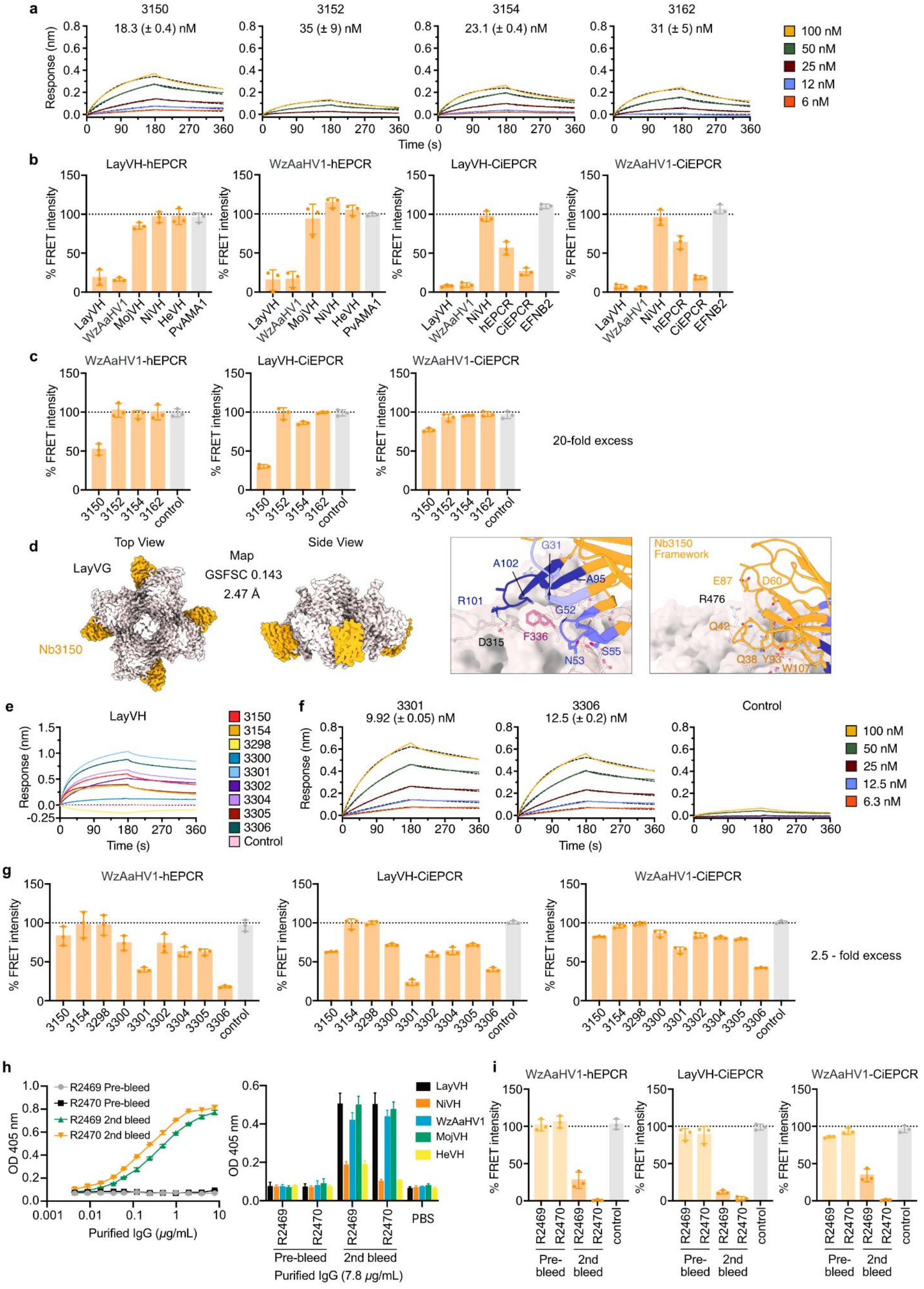
Characterisation of rationally-designed nanobodies and rabbit polyclonal antibodies to LayV G protein. **(a)** BLI affinity curves using a two-fold serial dilution of recombinant LayV G protein head domain binding to immobilized nanobodies. Measurements were plotted (solid line) and fitted to a 1:1 binding model (black dashed line). *K*_D_ values are shown as means with standard deviations from two independent experiments (*n* = 2) and a representative binding curve is shown from a single experiment. **(b)** Parahenipavirus and henipavirus head domains inhibition of LayV-hEPCR, WzAaHV1-hEPCR, LayV-Ci EPCR, WzAaHV1-Ci EPCR was analyzed in FRET-based assays. Proteins were mixed with FRET pairs at a 16-fold molar excess. PvAMA1 included as a control. **(c)** Nb3150 blocked WzAaHV1-hEPCR, LayV-Ci EPCR, WzAaHV1-Ci EPCR using a FRET-based binding assay. **(d)** Final maps of cryo-EM of nanobody 3150 (gold) bound to LayV G (light pink). Nanobody 3150 interacting residues with LayV G protein (Light pink), nanobody CDR loops are depicted in light blue (CDR1) mid blue (CDR2) and dark blue (CDR3), framework residues are coloured gold. The Phe336 sidechain of LayV G interacts with Gly 31 (CDR1), Gly 52 (CDR2) and Ala 102 (CDR3) of nanobody 3150 forming a pocket around the residue sidechain. Residue R101 of the CDR3 loop additionally forms a salt bridge with D315 of LayV G, which is an important binding determinant in the EPCR complex. **(e)** BLI binding analysis of LayV G protein head at a single concentration to optimized sequence variants of Nb3150. One representative from two independent experiments is shown. **(f)** BLI affinity curves using a two-fold serial dilution of recombinant LayV G protein head domain binding to immobilized nanobodies. WNb36 included as a nanobody control. Measurements were plotted (solid line) and fitted to a 1:1 binding model (black dashed line). *K*_D_ values are shown as means with standard deviations from two independent experiments (*n* = 2) and a representative binding curve is shown from a single experiment. **(g)** Optimized sequence variants of Nb3150 (numbered 3298 to 3306) contained some nanobodies with improved receptor blocking activity compared to 3150. **(h)** Serial dilutions of purified rabbit IgG from pre-bleed and second bleed from rabbits R2469 and R2470 were assessed for binding to LayV G protein head domain by ELISA (left panel). Binding of purified IgG at a concentration of 7.8 µg/mL from R2469 and R2470 to LayV, NiV, WzAaHV1, MojV and HeV G protein head domains (right panel). Data represent mean of two technical replicates. All ELISAs were performed with two biological replicates and the graph shown is one representative. **(i)** Purified rabbit anti-LayV immune serum potently inhibited WzAaHV1 G protein binding to hEPCR and, LayV and WzAaHV1 G protein binding to Ci EPCR. FRET intensity was defined as 100% in the absence of treatment. Bars represent mean ± s.d. from three independent experiments.

**Supplementary Figure 9:**
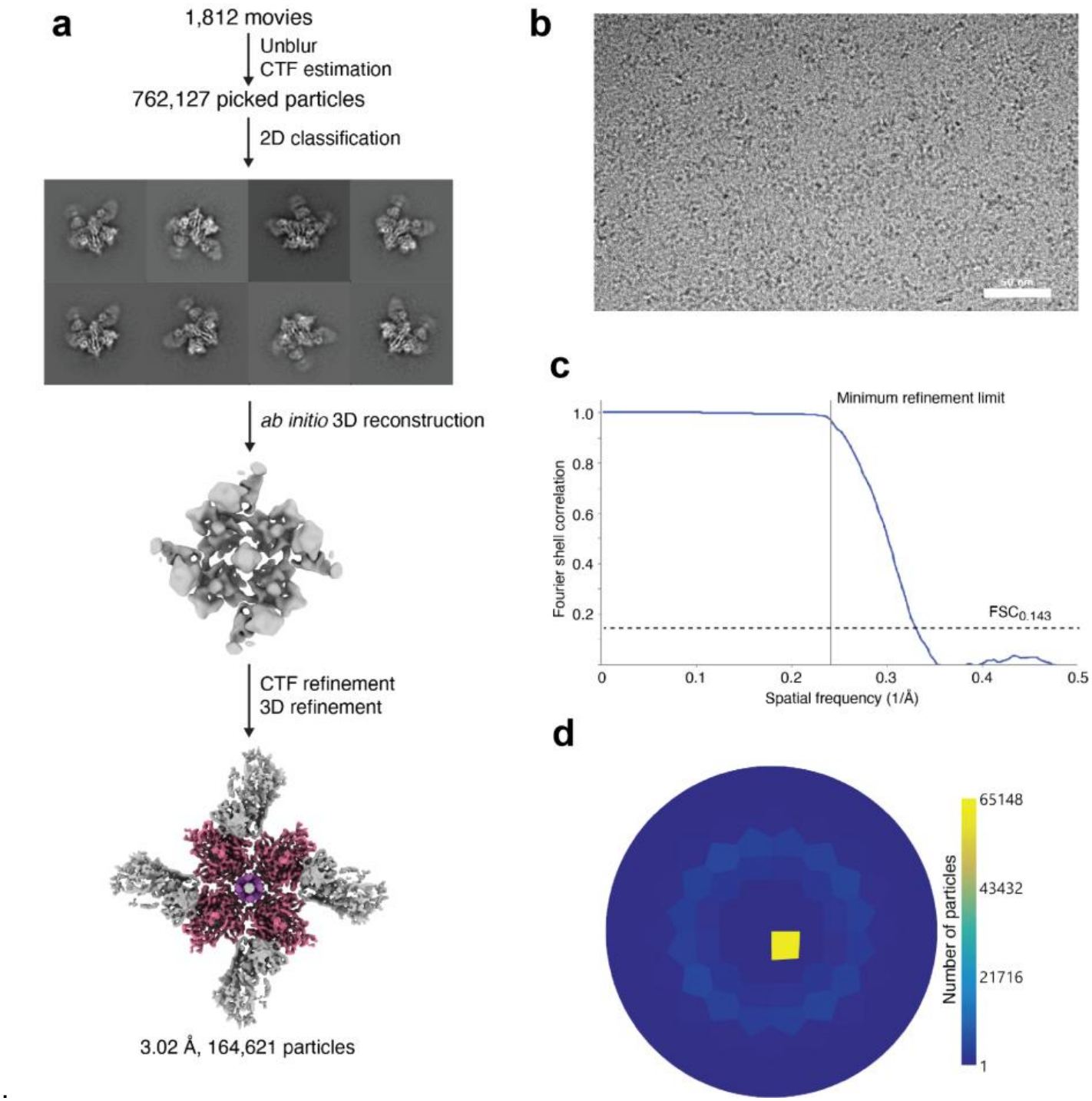
Single particle analysis of LayVG-NGE6 complex. (a) Analysis was conducted on cisTEM. 1,812 movies were unblurred and CTF estimated. Particles were curated based on 2D classification and progressed for 3D reconstruction, CTF refinement and 3D refinement. In the final 3D refinement, LayV G is coloured red and Fabs are coloured grey. (b) Representative micrograph for LayV G-NGE6 complex. Scale bar is 50 nm. (c) FSC curve with FSC cutoff at 0.143. (d) Angular distribution of particles used in final reconstruction.

## Materials and Methods

### Protein expression construct design

Protein expression plasmids encoding human receptor ectodomains were designed essentially as described^15^. This included the native signal peptide (for type 1 and GPI-anchored proteins) and a C-terminal rat Cd4d3+4-tag and an enzymatically biotinylatable peptide and 6-histidine purification tag. Ectodomains for the type II proteins were produced by cloning them into a plasmid encoding a mouse immunoglobulin kappa light chain signal peptide followed by the 6-histidine biotinylatable tag and Cd4d3+4 at the N-terminus. Henipavirus G proteins were cloned using the type II expression described above with the purification tags at the N-terminus. To express the head regions of the G proteins, protein truncations were as follows: Langya (A0AAX3C924) P159-S624; Nipah (Q9IH62) P163-T602; Mojiang (W8TIR7) T176-Y625; Wenzhou (A0AAE8XRT6) S202-K648; Hasua (WPS63720.1) T183-G629; Lechodon (WPS63706.1) S179-R627; C.olivieri (XOT37559.1) T178-V626; Denwin (A0AAE9KYI7) S175-R623; Melian (A0AAE9HQI4) T177-R628; Daeryong (A0AAE8BIV1) S180-R628; Gamak (A0AB38ZJR6) D174-T635; Wufeng (UOX73005) M173-T633; Hendra (O89343) Q71-S604; Cedar (A0A185KRV2) T94-C622; Ghana (I0E093) P181-R612; Angavokeli (UVG43989) K69-G688; Salt Gully (XQM46514) N87-R636. Mutants in G proteins to determine receptor binding dependencies were made by gene synthesis (Twist Biosciences). cDNAs encoding full-length F and G proteins for LayV, MojV, WzAaHV1, and HasV viruses were cloned into the pTT3 transient transfection plasmid.

The entire ectodomain of EPCR or full length cDNA from different species were as follows: *Homo Sapiens* (Q9UNN8) *Bos taurus* (Q28105); *Cricetulus griseus* (G3HAQ0); *Elephantulus edwardii* (XP_006881534); *Felis catus* (A0ABI8A1V8); *Mus musculus* (Q64695); *Myotis brandtii* (S7PYT1); *Oryctolagus cuniculus* (G1TBZ0); *Rattus norvegicus* (Q4V8I1); *Suncus etruscus* (XP_049635310); *Sorex araneus* (XP_004612598.1); *Equus caballus* (XP_070103512.1); *Sus scrofa* (NP_001156878.1); *Canis lupus familiaris* (A0A8C0PI62); *Capra hircus* (A0A452FJS6). The *Crocidura* spp. *Epcr* sequence was identified by using *Sorex araneus Ecpr* sequence to search the *Crocidura indochinensis* genome^25^ using blastn.Three contigs were identified matching coding exons: PVKC010069082 (exon1), PVKC010273218 (exon 2) and PVKC010116889 (exons 3 and 4). Splice donor and acceptor sites were identified at the 5’ and 3’ end of the exons and a full length cDNA assembled. All protein expression constructs were made by gene synthesis with human codon optimisation (Twist Biosciences).

### Expression and purification of recombinant proteins for SAVEXIS

The human receptor ectodomain library (1529 proteins), viral G protein ectodomains and EPCR ectodomains were expressed and purified as soluble recombinant enzymatically biotinylated proteins by transient transfection of suspension-grown HEK293-6E cells essentially as described^15^. Recombinant ectodomains were enzymatically biotinylated during expression by cotransfection with a plasmid encoding a secreted form of the *E.coli* BirA protein biotin ligase^26^. Proteins were purified using His MultiTrap plates (GE Healthcare) using a bespoke 96-position pneumatic press^27^. All proteins were resolved by SDS-PAGE to check purity and integrity.

### Systematic extracellular protein interaction discovery (SAVEXIS)

Large scale systematic human receptor binding assays were performed using the SAVEXIS (Scalable Arrayed Multi-valent Extracellular Interaction Screen) assay as previously described^15^. In brief, monobiotinylated ectodomain constructs were gradually added to streptavidin-HRP conjugate (Pierce: 21130) for one hour at room temperature in HEPES-buffered saline (HBS) containing 2% BSA to form highly avid enzyme conjugated “preys”. Preys were further diluted 20-fold in the same buffer and applied to 1536-well plates containing 1529 purified and normalised monobiotinylated human receptor ectodomains that were captured in an oriented manner in streptavidin-coated 1536-well microtitre plates and incubated for one hour at room temperature. Plates were washed three times with HBS containing 0.1% Tween-20 and 0.8nM desthiobiotin. Protein interactions were visualized by detecting captured prey complexes by adding the HRP substrate TMB/E solution (Merck ES001). Oxidation reactions were stopped by addition of a NaF solution to 0.15%. Absorbance readings at 652 nm were processed using a median polished Z-score with the significance threshold set to Z > 2 as described^15^.

To block LayV-EPCR interaction, 1:2 serial dilutions from 4µg/mL of mouse anti-EPCR monoclonal antibody (Merck MABS1271) were added to immobilised EPCR an incubated for 1h before adding SA-HRP tetramerized LayV glycoprotein. 4µg/mL of IgG kappa isotype control (Biolegend MOPC-21) was used as a control.

### Cell culture and viruses

Human lung carcinoma epithelial cells (A549, ATCC CCL-185) were maintained in RPMI-1640 with L-glutamine and sodium bicarbonate (HyClone). Syrian golden hamster kidney cells (BHK-21; ATCC CCL-10) were maintained in high-glucose Dulbecco’s Modified Eagle’s Medium (DMEM, HyClone) with L-glutamine. Both media were supplemented with 10% heat-inactivated fetal bovine serum (FBS; Sigma-Aldrich), 100 units/mL of penicillin and 100μg/mL of streptomycin (HyClone). Adherent HEK293T were cultured in Dulbecco’s modified Eagle medium (DMEM, Gibco) supplemented with 10% FBS, 100 units/mL of penicillin and 100μg/mL of streptomycin (Gibco). Suspension HEK293-6E cells were grown in FreeStyle F17 Expression Medium (Gibco) supplemented with 8mM GlutaMax (Gibco) 0.5μg of G418 and 24μg/mL of Biotin when indicated (Scientificlabs). Cells were cultured at 37 °C, 70% humidity, 5% CO2.

### CRISPR gene editing

Clonal EPCR-deficient lines were generated using CRISPR-Cas9 editing in the parental A549 cell line. Single guide RNA (sgRNA) sequence (5’-GGGCTGCAGCTGAATGATCG-3’) targeting *EPCR* was selected from the human CRISPR knockout pooled library (Brunello) and cloned into the pSpCas9(BB)-2A-GFP (PX458) backbone (Addgene 48138). A549 cells were transfected with the *EPCR*-PX458 plasmids using Lipofectamine™ 3000 transfection reagent (Invitrogen L3000015) according to the manufacturer’s protocol. At 48 hours post-transfection, GFP-positive cells were single-cell sorted into 96-well plates using a BD FACSAria™ II. Clonal lines were expanded and genotyped. Populations of clonal cells were lysed using QuickExtract™ DNA Extraction Solution (Lucigen QE09050), and the region encompassing the sgRNA-targeted site was amplified by PCR using sense primer (5’-AGAGCCGAGGGTGAAA-3’) and anti-sense primer (5’-TTCTTAGCGGGGACAAC-3’). Sanger sequencing data were analyzed using CRISPR Edits (ICE) Analysis tool v3.0 (EditCo Bio) and Snapgene. Two clones (KO 1 and KO 2), which encoded out-of-frame loss of function mutations, were shown to lack expression of EPCR by western blotting. Subsequently, a cDNA encoding a codon-optimized full-length human EPCR (GenBank: XP_047295787.1) with C-terminal FLAG-tag was cloned into the lentiCas9-Blast (Addgene, 52962) plasmid, replacing the Cas9 coding sequence to generate EPCR-complemented and EPCR-overexpressing cells. Lentiviruses were generated by transfecting HEK293T cells with the transfer vector, pMDLg/pRRE, pRSV-ReV and pMD2.G and collecting the supernatant after 48 hours. A549, A549 EPCR-KO clonal cells and BHK-21 were transduced with lentiviruses and subjected to blasticidin selection for 7 days (10µg ml^-1^) (Gibco, A1113903). EPCR-complemented and EPCR-overexpressing cells were subsequently confirmed by Western blot analysis. Briefly, an EPCR polyclonal antibody (Invitrogen, PA5-32217) and Anti-Hsp90 alpha antibody (Abcam, ab2928) were used as primary antibodies, and detected using horseradish peroxidase (HRP)-conjugated rabbit IgG antibody (R&D Systems, HAF008) secondary antibody. The PVDF membrane was imaged using the ChemiDoc MP Imaging System (Bio-Rad).

### Virus infection assays using pseudotyped viruses

Pseudotyped viral particles were generated using two different production systems to investigate LayV viral entry. First, pseudotyped viruses were produced by transfecting HEK293T cells with plasmids encoding full-length F and G proteins, the HIV-1 p8.91 packaging (Gag/Pol) plasmid, and a plasmid encoding the HIV-1 packaging signal and luciferase reporter gene (pCSFLW). Twenty-four hours after transfection, the media was replaced and the supernatant containing the pseudovirus was collected at 48 and 72 hours post transfection. Pooled media was centrifuged for ten minutes at 4,000rpm to remove cellular debris and stored at −80 °C until use.

Adherent HEK293T cells were transfected with plasmids encoding full-length EFNB2 or EPCR 16 hours before infection. 20,000 cells were plated in a 96-well plate and infected 1:1 with the pseudovirus preparation for 72 hours. To quantify virus infection 50 µL of “Bright-Glo” luciferase substrate (Promega) diluted 1:1 in PBS were added per well and luminescence was measured using a Spark Multimode Microplate reader.

To perturb pseudotyped virus entry, a mouse anti-EPCR monoclonal antibody (Merck MABS1271) was added to the cells at 10µg/mL and incubated for one hour before adding the pseudoviruses. For both pseudovirus production and receptor expression we used lipofectamine LTX (Promega) according to the manufacturer’s instructions.

VSV pseudotyped with LayV F and G proteins was produced as described, with modifications^28^. Langya VSV pseudotyped virus was generated by transfecting 10µg full length LayV F and G expression plasmids. 16-20 hours post transfection, the medium was replaced for Opti-MEM I (1X) + GlutaMAX (Gibco, 51985-034) and cells were infected with vesicular stomatitis virus ΔG-luc seed virus at a multiplicity of infection of 1. Cells were washed three times with PBS and replaced with medium containing anti-VSV-G [8G5F11] antibody (Kerafast, EB0010). The supernatant was collected at 40 h post-infection cleared by centrifugation at 2000× g for 5 min and stored at 4°C until use.

Adherent A549 WT, WT+EPCR, KO1, KO2, corresponding EPCR-complemented cell lines, BHK-21 WT and EPCR-overexpressing BHK-21 were infected with Langya F and G VSV pseudotyped virus at 6 × 10^4^-2 × 10^5^ RLU. At 18–20 h post-infection, an equal volume of ONE-Glo luciferase substrate (Promega, E6120) was added and the luminescence signal was measured using a Cytation 5 microplate reader (BioTek) with Gen5 software (Version 3.03.14).

### Cell surface protein binding using flow cytometry

Suspension-grown HEK293-6E cells were transfected with plasmids encoding full-length *EPCR* cDNA essentially as described^27^. After 48 hours, cells were harvested and washed in PBS before resuspending 10^7^ cells in 600 µL of Zombie NIR™ dye diluted 1:600 in PBS and incubated for 30 mins on ice. Cells were then washed first with PBS, then with PBS-1%BSA and 0.5×10^6^ cells were aliquoted into 1.5mL tubes. Cells were pelleted and resuspended with 250 µL of appropriate soluble biotinylated virus G protein clustered around a phycoerythrin-streptavidin conjugate and incubated for one hour on ice in the dark. Finally, cells were washed in PBS-1%BSA and transferred to a 96-well plate. Data were acquired on a CytoFLEX flow cytometer and analysed using FCS express software. To prevent the interaction a Rb monoclonal antibody (Invitrogen MA569264) was added to the G protein dilutions at 8µg/mL. We used anti-LRRC15 Rb monoclonal antibody (Abcam EPR8188(2)) as a control.

### Surface plasmon resonance

Surface plasmon resonance studies were performed using a Biacore T200 instrument (Cytiva) essentially as described^29^. Enzymatically monobiotinylated virus G proteins were dialysed against HBS and captured on a streptavidin-coated CAP chip. Nine hundred RU of biotinylated NiV G was captured in the reference flow cell and approximate molar equivalents of the query virus G proteins were immobilized in the other flow cells. Purified human EPCR ectodomain was separated by size exclusion chromatography on a Superdex 200 Tricorn 10/600 column (Cytiva) in HBS just prior to use in SPR experiments to remove any protein aggregates that might influence kinetic measurements. Increasing concentrations of purified human EPCR ectodomain were injected at high flow rates (100 µL/min) to minimise rebinding effects and determine kinetic parameters. The surface was regenerated with a pulse of 5 M NaCl at the end of each cycle. Duplicate injections of the same concentration in each experiment were super imposable demonstrating no loss of activity after regenerating the surface. Binding data were exported and analysed with GraphPad. All experiments were performed at 37°C using HBS-EP as the analysis buffer.

### *in vitro* infection with authentic Langya virus

Langya live virus was isolated, propagated and titrated in A549 as previously described^30^. Briefly, virus isolation was performed by inoculating a monolayer of A549 cells with supernatant from a LayV-positive shrew organ homogenate. Virus RNA was extracted from the supernatant of each passage and verified by RT–PCR amplification.

Confluent A549 WT, WT+EPCR, KO.2, KO.2+EPCR monolayers were incubated with LayV at 4×10⁷copied/m for two hours at 37 °C. Subsequently, unbound virus was removed after three washes with PBS, and the cells were resuspended in fresh medium. Cell culture supernatants were collected at 8, 24, 48, 72 and 96 hours post infection, and infected cells were washed once with ice-cold PBS, lysed and total RNA was extracted using RNeasy Micro Kit (Qiagen, 74004) according to the manufacturer’s protocol. LayV mRNA and human *GAPDH* were quantified by RT-qPCR using PrimeScript one step RT-PCR Kit (Takara RR064A) with the following primers and probes: LayV-L-sense (5’-TAAGCGACAAACCACAAGATAAT-3’), LaV-L-anti-sense (5’-AGACCACCTCACCCCAGAAAT-3’), LayV-L Probe (5’-HEX-AGATTTTCTGCATTCCC-3’), huGAPDH-sense (5’-CCTAGGGCTGCTCACATATTC-3’), and huGAPDH-anti-sense (5’-CGCCCAATACGACCAAATCTA-3’) and huGAPDH Probe (5’-TCCTCATGCCTTCTTGCCTCTTGT-BHQ1-3’). Fold changes in viral RNA were calculated using the 2^-ΔΔCt^ method after normalization to *GAPDH* RNA levels. Viral RNA in the culture supernatants was extracted using QIAamp viral RNA kits (Qiagen 52904) and quantified using RT-qPCR as described above. RT-PCR was performed on a Pangea 6 Real-Time PCR System (Aperbio, China).

### Immunofluorescence staining of real LayV infected cells

A549 WT, WT+EPCR, KO.2, KO.2+EPCR cells were infected at 4×10⁷copied/ml. At 72 hours post infection, cells were fixed with 4% formaldehyde, and permeabilized with 0.5% Triton X-100 in balanced salt solution. Cells were incubated overnight at 4 °C with Langya Virus nucleocapsid protein polyclonal antibody (abbexa 457662, 1:500 dilution). After washing with PBS, cells were incubated with goat anti-rabbit secondary antibody (Applygen C1309, 1:1000 dilution) at 37°C for 2 h. The nuclei were stained with DAPI solution (Beyotime P0131) at room temperature for 10 min. Images were obtained using a fluorescence microscopy (Leica DMi8).

### Protein Expression and Purification for structural studies

Virus Heads and Tetramers for Cryo-EM, BLI and FRET: Plasmids were transfected in ExpiCHO suspension cells (ThermoFisher), which were maintained in suspension at 37°C, ≥80% relative humidity, 8% CO_2_ and shaking at 120 rpm. Transfection was performed using the ExpiFectamine CHO Transfection Kit following the manufacturer’s max titer protocol (Thermo-Fisher/Gibco A29129) and temperature reduction to 32°C from Day 1 post transfection. After 11-12 days at 32°C, the supernatant was collected by centrifugation and filtered through a 0.22 µm filter. The twin-strep tagged viral head domains were individually purified by loading the supernatant supplemented with Biolock Blocking solution (using manufacturer’s protocol parameters; IBA 2-0205-050) on a 1mL StrepTrap XT column for every 100mL of supernatant (Cytiva Cat 29401317) and eluted using 1X BXT Streptactin Elution Buffer (made from 10X concentrate; IBA 2-1042-025). Elution fractions containing the respective proteins were pooled and concentrated using a 10 K MWCO Amicon Ultra-15 centrifugal filter unit (Merck Millipore UFC901096) for virus head domains. A second step purification was performed on Superdex 200 10/300 Increase GL size exclusion chromatography column (Cytiva 28990944) pre-equilibrated with 20 mM HEPES pH 7.5 150 mM NaCl for functional and structural characterization studies. Viral tetramers were purified with the steps above with the following variations; using 30 K MWCO Amicon Ultra-15 centrifugal filters unit (Merck Millipore UFC903096) for concentrating and buffer exchanging the elution fraction and Superose 6 Increase 10/300 GL (Cytiva 29091596) for size exclusion chromatography.

Human and Animal EPCRs for Cryo-EM, BLI and FRET: Plasmids were transfected in Expi293F suspension cells (ThermoFisher), which were maintained in suspension at 37°C, ≥80% relative humidity, 8% CO_2_ and shaking at 120 rpm. Transfection was performed using the ExpiFectamine 293 Transfection Kit following the manufacturer’s protocol (Thermo-Fisher/Gibco A14525). After six days, the supernatant was collected by centrifugation, filtered through a 0.22 µm filter and magnesium chloride was added to a final concentration of 10 mM. The His-tagged EPCR proteins were individually purified by loading the supernatant on a 1 mL or 5 mL HisTrap Excel HP column (Cytiva Cat 17371206) pre-equilibrated with binding buffer (5 mM imidazole pH 7.5, 500 mM NaCl, 20 mM HEPES pH 7.5). A stepwise wash with binding buffer was performed prior to eluting the EPCRs with Ni-NTA IMAC chromatography elution buffer (400mM imidazole pH 7.5, 500mM NaCl, 20mM HEPES pH 7.5). Elution fractions containing the respective proteins were pooled and concentrated using a 10K MWCO Amicon Ultra-15 centrifugal filter unit (Merck Millipore UFC901096). A second step purification was performed on Superdex 200 10/300 Increase GL size exclusion chromatography column (Cytiva Cat 28990944) pre-equilibrated with 20 mM HEPES pH 7.5 150 mM NaCl for functional and structural characterization studies.

### Cryo-EM data collection and processing

Parahenipavirus G protein tetramers were complexed with EPCRs and nanobodies at a 1:4.5 molar ratio respectively prior to incubation at room temperature for 30 mins and subsequently purified using a Superose 6 Increase 10/300 GL (Cytiva 29091596) chromatography column pre-equilibrated with 20 mM HEPES pH 7.5 150 mM NaCl. Tetramer-EPCR or tetramer-nanobody complexes which did not complex via size exclusion chromatography were mixed at a 1:1 ratio. Complexes were concentrated to 3-4 mg/mL prior to grid preparation and 0.02% Fluorinated octyl maltoside (FOM) (LayV Human EPCR) or 0.1% N-decyl-β-D-maltopyranoside (DM) (all complexes) was added^31^.

Grids (Quantifoil Cu R1.2/1.3 or UltrAufoil R1.2/1.3) were glow discharged in air and 4 µL of the tetramer complexes were applied to the grids at 20°C and 100 % humidity. Grids were plunge-frozen in liquid ethane using a Vitrobot Mark IV (Thermo Fisher Scientific, USA) using a blot time of 5 s and blot force 10. Datasets were collected on Titan Krios G4 (Thermo Fisher Scientific, USA) 300 kV electron microscope using a Falcon 4i detector (Thermo Fisher Scientific, USA) in electron counting mode at a pixel size of 0.639 Å (120, 000 x magnification) and total exposure of approximately 50 e^-^/Å^2^. A defocus range of −0.6 – −2.0 μm was applied.

For each dataset, 10,000-12,000 movies were imported into Cryosparc v4.x^32^ and underwent motion correction and CTF parameter estimation using the patch motion correction and patch CTF estimation jobs respectively (Supplementary Fig. 4). Particles were picked from accepted micrographs using blob picking with a diameter of 110-160 Å, minimum separation distance of 0.7 and subsequent manual curation. Particles were extracted using box size 512 pixels and binned 4x (128 pixels). Extracted particles were subjected to several rounds of 2D classification and a subset of particles were used to build ab-initio models. Model building was followed by two rounds of hetero-refinement and 3D classification. For all but the MojV-CiEPCR complex, particle classes containing four copies of receptor or nanobody were selected, re-extracted with binning to 384 pixels and inputted to non-uniform refinement with C4 symmetry imposed. For MojV-CiEPCR, particles with one copy of the receptor per tetramer were selected, re-extracted to 384 pixels and inputted to non-uniform refinement with C1 symmetry. Subsequently particles underwent global and local CTF refinement and reference-based motion correction before a final non-uniform refinement was carried out.

Initial models of LayV G protein PDB IDs 8VWP, 8TVI, human EPCR PDB ID 7OKS, and nanobody 3150 (generated by BoltzGen^33^)) were docked into the cryoEM maps in ChimeraX^34,35^. Residues were mutated as necessary for WzAaHV1 and MojV G proteins and for CiEPCR, models were then refined using Coot (version 0.98,^36^) and Phenix^37^ real space refinement against the Cryosparc generated maps and post-processed maps generated using EMReady^38,39^. Model quality was validated using Molprobity, protein and ligand interfaces were analyzed using PISA and figures were prepared using ChimeraX^34,35^ and Pymol (version 3.1.6.1, Schrodinger LLC).

### Computational nanobody design

Nanobody candidates were generated using a BoltzGen-based^33^ workflow using the nanobody-anything design protocol. A previously published structural model of the LayV G tetramer (PDB:8VWP) was trimmed to produce a monomeric structure that was then used as the target antigen. Nanobody candidates were generated using the universal VHH framework previously described^40^ with its three complementarity-determining regions (CDR1, CDR2 and CDR3) designated as variable regions for de novo generation. To introduce sequence and structural diversity, CDR1 and CDR2 were each permitted to vary between 6 and 8 amino acids in length, while CDR3 was permitted to vary between 10 and 20 amino acids. A total of 40,000 candidate nanobody designs were generated, comprising 20,000 designs targeting each of two distinct epitopes: the receptor-binding site, defined using residues 313-317, 331-341 and 422-428, and a hydrophobic pocket resembling the EFNB2 binding site present on other henipaviruses, defined using residues 292, 366 and 493. The resulting predicted complexes were subjected to BoltzGen’s default structural analysis and filtering process.

Following initial generation and filtering with BoltzGen, candidate nanobodies were subjected to further computational evaluation using a multi-algorithmic filtering approach incorporating five independent programs: FoldX^41^, AbNatiV2^42^, NanoMelt^43^, TEMPRO^44^ and TANGO^45^. These tools were used to assess predicted binding energetics, sequence nativeness, thermal stability and aggregation propensity, respectively. Candidates were excluded from the final shortlist if they exhibited a FoldX interaction energy greater than −10 kcal/mol, a predicted Tₘ below 60 °C in either NanoMelt or TEMPRO, an AbNatiV2 VH2 or VHH2 nativeness score below 0.6, or a TANGO aggregation score above 450. The remaining candidates were subsequently prioritised according to their FoldX interaction energies and their predicted antigen–nanobody complexes were manually inspected to select candidates for experimental testing.

### Optimization of nanobody 3150

The affinity of nanobody 3150 was optimized using a custom implementation of the EvolveX pipeline (https://github.com/SwitchLab-VIB/EvolveX/), which extends its original Metropolis-based acceptance criterion to incorporate a weighted objective combining predicted changes in FoldX interaction energy, nanobody stability and sequence divergence from the parental sequence. Additional constraints were introduced to limit excessive mutation accumulation and discourage overrepresentation of selected amino acid residues.

Using the nanobody 3150–LayV G cryo-EM structure, four distinct strategies were used for the selection of target residues for mutation via EvolveX: (i) all nanobody residues within 5 Å of the antigen, including framework residues; (ii) all residues within CDR2 and CDR3, together with residue 42, a framework residue identified through structural inspection as a potentially important contributor to antigen recognition; (iii) all CDR2 and CDR3 residues, with residue 42 mutations restricted to either aspartate (D) or asparagine (N); and (iv) only nanobody CDR residues within 5 Å of the antigen, and residue 42 similarly restricted to D or N.

For each condition, 50 mutant models were generated, yielding 200 models across the four optimization strategies. Candidates were ranked according to their predicted FoldX interaction energies, and the 10 most favorable designs from each condition were shortlisted for further evaluation. From these 40 shortlisted designs, a final panel of eight candidates was selected for experimental testing through manual inspection of the predicted LayV G–nanobody complexes, considering the structural plausibility of the introduced substitutions, their local molecular environments and their potential effects on antigen recognition. In addition to the computationally optimized candidates, two other nanobody variants were manually designed by combining favorable substitutions identified during the EvolveX optimization process.

### Nanobody expression and purification

Nanobodies were expressed in *Escherichia coli* WK6 cells. Cultures were induced at OD_600_ of 0.7 with 1 mM IPTG and grown overnight at 28°C. Cell pellets were harvested, resuspended in 20% (w/v) sucrose, 5 mM imidazole pH 7.5, 150 mM NaCl PBS and incubated for 15 min on ice. 5 mM EDTA pH 8.0 was added followed by an incubation on ice for 20 min. After this incubation, 10 mM MgCl_2_ was added, and periplasmic extracts were harvested by centrifugation. The supernatant was loaded onto a 1 mL HisTrap Excel column (Cytiva) in 5 mM imidazole pH 7.5, 100 mM NaCl PBS and the nanobodies eluted with 400 mM imidazole pH 7.5, PBS, before being concentrated and buffer exchanged into PBS.

### Biolayer interferometry for single concentration binding analysis and affinities

Single concentration binding of monomeric nanobodies to the head domain of LayV was assessed using the Octet RED96e instrument (FortéBio). Assays were performed at 25°C in solid black 96-well F-bottom plates (Greiner-Bio One 655209) agitated at 1,000 rpm. Kinetic buffer was composed of PBS with 0.1% (w/v) BSA and 0.05% (v/v) Tween 20. A 60 s baseline step was applied before nanobodies were loaded onto Penta-His antibody capture sensors (Octet HIS1K) by submerging sensor tips in 5 µg/mL of each nanobody to a response of 0.5 nm, followed by a baseline in kinetic buffer for 60 s. Association measurements were performed for 180 s using a single concentration of LayV at 500 nM and dissociation was measured in kinetic buffer for 180 s. Sensor tips were regenerated using a cycle of 5 s in 10 mM glycine pH 1.5 and 5 s in kinetic buffer repeated five times. Binding analysis was performed with Octet Data Analysis 11.1 software to determine curve response values. Non-specific binding was corrected by subtracting the response of an irrelevant nanobody-loaded sensor.

Affinity measurements were performed using the same parameters as the above method with the following modifications. Association measurements using nanobodies were performed using a two-fold dilution series of LayV head domain from 6.3 nM - 200 nM for 180 s and dissociation was measured in kinetics buffer for 180 s. Curve fitting analysis was performed with Octet Data Analysis 10.0 software using a global fit 1:1 model to determine *K*_D_ values and kinetic parameters. Curves that could not be fitted were excluded from the analysis. The mean kinetic constants reported are the result of two independent experiments. Our data shows *R*^2^ values of > 0.99 and X^2^ < 0.1 representing a statistically reliable goodness-of-fit of experimental data against the expected binding model (Supplementary Table S2).

### Fluorescence Resonance Energy Transfer (FRET) Assay

The head domains of LayV and WzAaHV1 viruses were labeled with N-hydroxysuccinimide ester-activated DyLight 488, while human EPCR was labelled with DyLight 594 (DL594) (Life Technologies). Dyes were dissolved in dimethyl sulfoxide (DMSO) (Sigma) and added to proteins at a five-fold molar excess. Following incubation for one hour at room temperature, unconjugated dye was removed using 7 kDa molecular weight cut-off Zeba spin desalting columns (Thermo Scientific). The average labeling ratios were 2.5 - 4.2 dyes per virus head domain and 1.4 - 2.7 dyes per receptor. In the complex formation assay, DL488-labeled virus head domains and DL594-labeled receptors were mixed at a 1:1 molar ratio in FRET buffer (50 mM Tris-HCl pH 6.8, 150 mM NaCl) to a final concentration of 0.3 µM each in a 10 μL reaction volume. For competition assays, the labeled FRET pairs were mixed at a 1:1 molar ratio, followed by the addition of either unlabeled proteins at a 16-fold molar excess, nanobodies at a 20-fold molar excess, or polyclonal antibodies at a 20-fold molar excess. Samples were measured in triplicate in Corning 384-well plates. 1 μL of 1% SDS was added to one triplicate sample to measure the background fluorescence. Fluorescence intensity was measured using the CLARIOstar Plus plate reader (BMG Labtech). DL488 donor fluorescence was measured using excitation and emission filters of 488/14-nm and 535/30-nm. DL594 acceptor fluorescence was measured using 575/20-nm and 630/40-nm filters. Sensitized emission was measured using 488/14-nm excitation and 630/40-nm emission filters. Data were analyzed using Prism 6 (GraphPad). To correct for bleed-through of dyes into the sensitized emission spectra, standard curves for both dyes were measured and the raw data was transformed by multiplying with the slope of the standards. The y-intercept from the standard curves indicated the background fluorescence when no dye was present. The FRET signal was calculated as: FRET signal = Raw sensitized emission – transformed DL488 emission – transformed DL594 emission – (mean y-intercept of standard curves). To compare between independent replicates, FRET signals were normalized by calculating the percentage FRET signal of each sample relative to the irrelevant protein or irrelevant nanobody control.

### Rabbit immunisation with Langya Tetramer and ELISA

Rabbits were bled prior to immunisation (pre-bleeds) to measure the baseline serum levels. On day 1, 150μg of LayV tetramer was mixed with an equal volume of complete Freund’s adjuvant and emulsified before injected subcutaneously into the rabbit at 4 injection sites. On days 28 and 56, 150μg of antigen was mixed with Incomplete Freund’s adjuvant and injected subcutaneously. Terminal bleeds were collected on day 68. Rabbit immunisations were performed by the Walter and Eliza Hall Institute (WEHI) Antibody Facility and animal ethics approval number 2026.012.

Antigen-specific antibody responses in rabbit sera were assessed by ELISA. 96-well microplates were coated with head domains of LayV, WzAaHV1, MojV, NiV and HeV at 1 µg/mL in 50 μL PBS at room temperature (RT) for one hour. Plates were washed with PBS containing 0.05% (v/v) Tween-20 (PBST) and blocked with 10% skimmed milk in PBST for one hour at RT. Purified pre-bleed (PB) and second bleed (2B) IgG from rabbits R2469 and R2470 at 8μg/mL were added to antigen-coated wells for 1 h at RT. Following washing with PBST, bound rabbit IgG was detected using an HRP-conjugated anti-rabbit IgG secondary antibody diluted in blocking buffer at 1:2000 and incubated for 1 h at RT. Plates were washed with PBST and developed using ABTS substrate. The reaction was stopped with 1 % SDS, and absorbance was measured at 405 nm using a microplate reader. All samples were analysed in technical duplicate, and data are presented as the mean absorbance values.

### Discovery of human neutralising antibody by phage display biopanning

Purified tetrameric LayV G was used to enrich a naïve human single-chain variable fragment (scFv) phage display library for antigen-specific binders. Nunc MaxiSorp immunotubes (Capitol Scientific) were coated with 50 µg/mL LayV G overnight at 4 °C. The following day, immunotubes were washed three times with PBS and blocked with 2% milk in PBS (MPBS) for 1 h. Concurrently, a purified naïve phage library stock (10¹³ CFU/mL) was blocked under the same conditions. Blocked phage was transferred to an uncoated immunotube and incubated with rotation for 1 h at room temperature to deplete nonspecific binders. The unbound phage fraction was subsequently transferred to a LayV G-coated immunotube and incubated with rotation for 1 h at room temperature. Following incubation, unbound phage was discarded, and the immunotube was washed three times with PBST, followed by three washes with PBS. Bound phage was eluted with 1 mL of 200 mM glycine (pH 2.5) by incubation with rotation for 8 min at room temperature. The eluate was immediately neutralised with 1 mL of 1 M Tris (pH 7.4).

The neutralised phage eluate was used to infect logarithmically growing XL1-Blue *E. coli* cells (Agilent Technologies) cultured in 2YT medium supplemented with 3 µg/mL tetracycline. Phage infection was allowed to proceed for 30 min at 37 °C, after which the culture was centrifuged at 2,000 × g for 10 min. The bacterial pellet was resuspended in 2YT medium and spread across 150-mm 2YT agar plates supplemented with 100 µg/mL ampicillin and 2% glucose (AmpGlu), followed by overnight incubation at 30 °C. The following day, bacterial colonies were collected and used to inoculate 50 mL of 2YT-AmpGlu medium, which was cultured until an optical density (OD₆₀₀) of 0.5-0.8. A total of 10¹¹ M13K07 helper phage (New England Biolabs) was then added, and the culture was incubated at 37 °C for 30 min without shaking, followed by a further 30 min with shaking to facilitate helper-phage infection. The culture was subsequently centrifuged at 2,000 × g for 10 min, and the bacterial pellet was resuspended in 2YT medium supplemented with 100 µg/mL ampicillin and 25 µg/mL kanamycin (AmpKan). The culture was then incubated overnight at 30 °C with shaking to facilitate phage production.

Cell culture supernatants were centrifuged at 3,200 × g for 20 min and collected. Phage particles were precipitated by adding one-fifth of the supernatant volume of 20% PEG-NaCl (PEG-6000, 2.5 M NaCl), followed by incubation on ice for 1 h. The solution was subsequently centrifuged at 10,000 × g for 15 min at 4 °C, and the resulting phage pellet was resuspended in 10 mL of ice-cold PBS. The precipitation procedure was then repeated, and the final amplified phage pellet was resuspended in 3 mL of PBS containing 20% glycerol for use in subsequent selection rounds.

Subsequent rounds of biopanning were performed as described above, with progressively reduced phage inputs of 10¹² and 10¹¹ for rounds 2 and 3, respectively. To increase selection stringency and enrich for higher-affinity binders, the number of washing steps before phage elution was increased to five washes in round 2 and ten washes in round 3.

### Polyclonal phage ELISA

Polyclonal phage pools obtained following three rounds of biopanning were assessed for enrichment of LayV G-specific binders by polyclonal ELISA. Briefly, Nunc MaxiSorp plates were coated with 2 µg/mL LayV G antigen overnight at 4 °C. The following day, plates were blocked with 2% MPBS for one hour at room temperature. Pre-blocked, serially diluted phage particles were subsequently added to the blocked plates and incubated for 1 h at room temperature. Plates were washed three times with PBST before the addition of HRP-conjugated anti-M13 antibody (Sino Biological), diluted 1:5,000 in 2% MPBS. Following incubation for 1 h at room temperature in the dark, plates were washed as described above. Bound phage was detected by the addition of 3,3′,5,5′-tetramethylbenzidine (TMB; Life Technologies), and the reaction was stopped with 1 M H_2_SO_4_. Absorbance was measured at 450 nm using a Varioskan plate reader (Thermo Scientific).

### Single clone phage isolation and screening

XL1-Blue *E. coli* cells recovered from the third round of biopanning were streaked onto 2YT-AmpGlu agar plates to obtain individual colonies. Single colonies were subsequently picked and cultured overnight at 37 °C with shaking. Phage production was initiated by the addition of 4 × 10⁸ PFU of M13K07 helper phage (New England Biolabs). Helper-phage infection was allowed to proceed at 37 °C for 30 min without shaking, followed by an additional 30 min with shaking. Bacterial cells were then collected by centrifugation at 3,200 × g for 10 min, and the resulting pellets were resuspended in 2YT-AmpKan medium and incubated overnight at 30 °C with shaking to facilitate phage production. Cell culture supernatants containing phage were collected by centrifugation at 3,200 × g for 10 min and blocked in 2% MPBS for 1 hr at room temperature. Blocked phage was used in ELISAs against LayV G to identify binders as previously described. Positive binders were upscaled for DNA extraction and sequenced by Sanger sequencing at the Australian Genome Research Facility.

### Human IgG and hEPCR-Fc production and purification

Sequences encoding the NGE6 HC and LC variable regions were synthesised as eBlocks by Integrated DNA Technologies (IDT) and cloned into pNBF mammalian expression vectors containing the corresponding human HC and LC constant regions using In-Fusion cloning (Takara Bio), as previously described^46^. Sequence-confirmed NGE6 HC and LC plasmids were co-transfected into ExpiCHO-S cells (Thermo Fisher Scientific) at a ratio of 1:3, according to the manufacturer’s instructions. At seven days post-transfection, culture supernatants were harvested by centrifugation at 4,000 × g for 30 min, and recombinant antibodies were purified using a HiTrap Protein A HP column on an ÄKTA fast protein liquid chromatography (FPLC) system (Cytiva). Briefly, the Protein A column was equilibrated with five column volumes (CVs) of wash buffer (25 mM Tris, 25 mM NaCl, pH 7.4) before sample loading. Following sample application, the column was washed with 10 CVs of wash buffer, and bound antibodies were eluted using Protein A elution buffer (100 mM sodium citrate, 150 mM NaCl, pH 3.0). Antibody-containing elution fractions were immediately neutralised with an equal volume of 1.5 M Tris-HCl (pH 8.8) and subsequently buffer-exchanged into PBS using 30 kDa molecular weight cut-off (MWCO) centrifugal filter units (Amicon).

hEPCR (NP_006395.2, residues 18-210) gene was subcloned into a mAbXpress mammalian expression vector containing hIgG1 Fc using inFusion cloning (TakaraBio)^46^ hEPCR-Fc was expressed in ExpiCHO-S cells and purified using a HiTrap Protein A HP column as previously described for antibody purification.

### NGE6 Fab production and co-complex

The NGE6 heavy-chain variable region was amplified and subcloned into a pNBF mammalian expression vector encoding the human Fab heavy-chain constant region (CH1), enabling expression of NGE6 as a Fab fragment. A short C-terminus c-Tag (GSGEPEA) was included for purification. NGE6 HC Fab and LC vectors were transfected into ExpiCHO-S cells (ThermoFisher), as previously described. NGE6 Fabs were purified from cell culture supernatants 7 days post-transfection using a CaptureSelect cTag column (ThermoFisher) on an ÄKTA FPLC. Briefly, the column was equilibrated with 5 CVs of Tris-buffered saline (TBS) before sample loading. Following sample application, the column was washed with 10 CVs of TBS. NGE6 Fab was eluted using a high salt elution buffer (2 M MgCl_2_, 20 mM Tris, pH 7.2) and was exchanged to TBS using a 10K MWCO centrifugal filter units (Amicon).

The Langya virus G protein sample was mixed with NGE6 Fab fragment in 1:1 ratio at 0.4 mg/mL final concentration, supplemented with 0.05% Lauryl maltose neopentyl glycol (LMNG). UltrAuFoil R1.2/1.3, 300 mesh holey gold foil grids (Quantifoil Micro Tools GmbH) were glow-discharged for 30s with a 15 mA current under an evacuated air pressure of 0.39 mbar in a PELCO easiGlow system (Ted Pella Inc). Each grid was applied with 4.0 μL sample, blotted single side using Janelia Leica EM GP2 at 4 °C and 100% relative humidity level for 1s before vitrification in liquid ethane.

### LayV G-NGE6 cryo-EM acquisition and data analysis

Movies of Langya virus G-E6 Fab complex particles embedded in vitreous ice were collected at liquid nitrogen temperature on Janelia Krios2 microscope (Thermo Fisher Scientific) equipped with a high-brightness Schottky FEG (X-FEG, Thermo Fisher Scientific) operated at 300kV, a Gatan Imaging Filter (GIF) with a 20 eV-wide energy slit and a K3 direct electron detector (Gatan). The K3 movies were recorded in super-resolution mode with correlative double sampling (CDS) counting mode, later resampled two-fold. Data was collected at a nominal magnification of 105,000 X. A defocus range of −0.8 – −2.6 μm was applied. The total electron dose of each movie was 60 e^-^/Å^2^ fractionated over 60 frames. Semi-automated data collection was carried out in SerialEM with customized Janelia scripts optimized for data quality and throughput. The data collection parameters are in Table S1.

Beam-induced motions of particles were corrected using Unblur of *cis*TEM2. Contrast transfer function (CTF) parameters were estimated from sums of 3 movie frames using *cis*TEM2. Particles were automatically picked *ab initio* using soft-edged disk templates internally generated on *cis*TEM2. The picked particle images were boxed, extracted and 2D classified using *cis*TEM2. The initial 3D reconstructions were carried out *ab initio*, followed by 3D refinement using *cis*TEM2 with refinement of beam tilt and per-particle CTF parameters.

### LayV G-NGE6 co-complex model building

The cryo-EM map was sharpened using DeepEMhancer^47^. Modelling of LayV G protein was performed through automatic building in ModelAngelo. The model of NGE6 fab was predicted using Alphafold 2. Using Coot v.0.9.8.1, glycan residues were added, and all protein residues were checked and further fitted into the EM map if required. Model refinement was performed using ISOLDE v.1.3 to reduce Ramachandran and rotamer outliers, and reduce model clashes to improve model quality. Bond length and bond angle refinements were performed using Phenix v.1.20.1–4487.

## Acknowledgements

We thank: Chee Wah Tan and Beng Lee Lim for technical advice and providing plasmids; Dr Connor Scott, Dr Martina Jones and Ms Devina Paramitha at The University of Queensland for their expertise and contributions, and members of HHMI Janelia Research Campus Cryo-EM Shared Resources Facility for helpful discussion and advice. This work was supported by the Cumming Global Centre for Pandemic Therapeutics at the Peter Doherty Institute for Infection and Immunity through grants to G.J.W., W-H.T. and D.G. The human receptor screening platform was supported by an MRC Partnership Grant (MR/X019705/1) awarded to D.B. and G.J.W. Antibody discovery work was supported through a National Health and Medical Research Council grant (NHMRC 2028995) to A.I. The authors acknowledge the use of Bio21 Advanced Microscopy Facility and the Walter and Eliza Hall Institute (WEHI) Cryo-EM Facility at the Ian Holmes Imaging Centre. W-H.T. is supported by National Health and Medical Research Council of Australia (NHMRC) Investigator Grant GNT2016908. L-J.C. was supported by NHMRC Investigator Grant GNT2041205. P.P. is supported by NHMRC GNT2021267 and the Drakensberg Trust. The work conducted in the Wang lab in Singapore is funded in part by the Singapore National Medical Research Council (OFLCG19May-0034) awarded to L-F.W.

## Data availability

Cryo-EM maps have been deposited in the EM Data Bank and the corresponding atomic coordinates have been deposited in the Protein Data Bank for Langya G-Human EPCR (EMDB 85135, PDB 48FL), Wenzhou G-Human EPCR (EMDB 85129, PDB 48FH), Langya G-Ci EPCR (EMDB 85112, PDB 48ED), Wenzhou G-Ci EPCR (EMDB 85117, PDB 48EG), Mojiang G-Ci EPCR (EMDB 85118, PDB 48EK) and Langya G-Nb 3150 (EMDB 85137, PDB 48FO).

## Author contributions

E. B.-R. discovered the receptor interaction and performed biochemical binding experiments and functional characterisation with contributions from G.G. and N.T.. P.P. solved cryoEM structures of G proteins with EPCRs and with nanobody with contributions from B.A.J. and D.G.. A.I. obtained funding and identified human scFv with contributions from N.H.. The human mAb structure with LayV G was determined by J.J. with contributions from A.I., Y.S.L., and Z.Y.. W.C.Y. performed CRISPR knockout in A549 cells with guidance from R.deA. and authentic virus experiments together with X.-A.Z. and W.L. A.J.R. managed the human receptor discovery platform. L.-J.C., J.J.C., L.L.T., and A.A. designed, expressed and characterised the anti-LayV G nanobodies. D.B., D.W., L.-F.W., W.-H.T. and G.J.W. obtained funding and managed the project.

